# One lesion, two geographies: thinning and loss of folding map different subfields in hippocampal sclerosis

**DOI:** 10.64898/2026.12.03.770997

**Authors:** Rodrigo Debona, Cristiane Ribeiro de Carvalho, Jean Costa Nunes, Kátia Lin, Roger Walz

## Abstract

Hippocampal sclerosis (HS) is usually identified and lateralized on MRI by volume loss, whereas its histopathology is described by subfield. We asked whether hippocampal surface features capture partly distinct aspects of HS, and whether HS-related asymmetry can be distinguished from physiological left-right asymmetry. In 121 adults with unilateral mesial temporal lobe epilepsy and HS, thickness, gyrification and curvature of the sclerotic and contralateral hippocampus were compared at 8,192 vertices of HippUnfold surfaces. A within-subject asymmetry index was compared with that of 124 age- and sex-matched healthy adults. Thinning and reduced gyrification overlapped less than expected by chance, although their effect maps showed only a weak negative correlation that was not significant against a spatial null. Thinning was largest in CA4 (*d* = *−*0.92) and reduced gyrification in CA1 (*d* = *−*1.01). Curvature increased most in CA1, not in CA4 as predicted. Healthy adults had a thinner left CA3 and CA4, and accounting for this changed the reading of CA3 according to the side of HS. Subfield-averaged surface features lateralized HS narrowly within a pre-specified non-inferiority margin of FreeSurfer subfield volumetry (AUC 0.95 versus 0.97), whereas vertex-wise features did not. Surface morphometry offers a complementary, subfield-resolved description of HS.

## Introduction

Hippocampal sclerosis (HS) is the most frequent lesion in surgically treated temporal lobe epilepsy and one of the most reliably recognized on MRI, where it appears as a smaller hippocampus with increased T2 signal and loss of internal architecture [1]. In clinical practice the lesion is mainly quantified and lateralized by its volume [2]. Histopathology, in contrast, describes HS by the distribution of neuronal loss across subfields: loss is most severe in CA1 and CA4 in the common ILAE type 1, predominates in CA1 in type 2 and in CA4 in type 3 [3], and these patterns relate to memory and outcome in ways that a single volume may not capture [4]. Subfield volumetry narrows this gap, but it still represents the hippocampus as a set of adjacent volumes.

The hippocampus can also be described as a folded sheet of archicortex, whose subfields lie as contiguous bands along one axis of the sheet and whose gross form depends partly on the folding of that sheet, most visibly in the digitations of the anterior hippocampus. Surface-based methods make this geometry explicit. HippUnfold reconstructs each hippocampus as inner, midthickness and outer surfaces and assigns every vertex a position in an intrinsic anterior-posterior and proximal-distal coordinate system, so that hippocampi can be compared vertex by vertex and subfields become regions of a common sheet [5, 6]. On this sheet, thickness reflects the width of the lamina, gyrification (the local ratio of folded to unfolded surface area) the degree of folding, and curvature the local bending. The framework has been related to histology [7] and incorporated into an open atlas [8]. Applied to temporal lobe epilepsy, it showed that the sclerotic hippocampus is thinner, less gyrified and more curved when these features are averaged over the whole structure [9], and that vertex-wise reductions of thickness and gyrification concentrate in CA1 and CA4 [8]. Earlier shape-based studies located the largest deformation of the sclerotic hippocampus in CA1 [10, 11], and local shape changes beyond CA1 have been described in MRI-negative temporal lobe epilepsy [12].

It remains unclear whether thickness and gyrification capture overlapping or partly distinct spatial patterns of HS. If both measures reflected mainly a common process of tissue loss, their effects would be expected to overlap spatially and to show similar subfield distributions. Alternatively, they may capture different aspects of the morphological change associated with sclerosis. Given the regional heterogeneity of hippocampal pathology and the anatomical complexity of hippocampal folding, we asked whether thinning and reduced gyrification have distinct spatial distributions across the subfields. Directional predictions were specified in advance as working hypotheses rather than as expectations established by the literature: thinning might be largest in CA4, which loses neurons in both ILAE types 1 and 3, and reduced folding largest in CA1 and the subiculum, which carry the digitations. A related question concerns the reference against which the lesion is read. Hippocampi of healthy adults are not perfectly symmetric, and the extent of their volume asymmetry is partly heritable [13]; structural asymmetry also varies across cortical regions [14].

A paired comparison between the sclerotic and the contralateral hippocampus does not account for this baseline, and neither does an asymmetry index, one of the most common lateralizing measures in temporal lobe epilepsy. To our knowledge, whether physiological asymmetry influences the reading of HS, and whether it does so differently for left and right lesions, has not been examined at the vertex level.

Comparing patients with healthy adults raises a practical difficulty that is common in clinical imaging. Patient cohorts are often acquired at a lower field strength than the normative datasets available for comparison, and when site coincides with diagnosis, harmonization methods cannot readily separate the scanner effect from the disease effect [15]. We approached this by restricting every patient-control comparison to a within-subject asymmetry index, which cancels a scanner effect acting equally on both hemispheres, and by using the healthy cohort only as a normative reference for that asymmetry.

We studied 121 adults with unilateral mesial temporal lobe epilepsy and HS (MTLE-HS) and 124 age- and sex-matched healthy adults processed with the same surface pipeline. Four hypotheses and one secondary hypothesis were fixed before the analyses reported here were run. The dissociation hypothesis states that thickness and gyrification effects occupy partly distinct territories of the hippocampal sheet. The gradient hypothesis states that the two features rank the subfields differently, with thinning largest in CA4 and reduced gyrification largest in CA1. The excess-asymmetry hypothesis states that the asymmetry of patients exceeds the physiological asymmetry of healthy hippocampi. The non-inferiority hypothesis states that surface features lateralize HS no worse than FreeSurfer subfield volumetry within a pre-specified margin. The secondary curvature hypothesis states that curvature increases most in CA4.

## Results

### Cohort and data quality

After exclusion of three participants whose HippUnfold segmentation failed quality control, 121 patients with unilateral MTLE-HS entered the analysis (73 left, 48 right). Their characteristics, and those of the 124 Cam-CAN participants sampled as the normative asymmetry reference, are given in Table 1. Age and sex of the Cam-CAN sample matched the patients with available demographic data (standardized mean difference in age below 0.01; 52% versus 53% women). The side of sclerosis assigned by the raters agreed with the ictal-onset lateralization of video-EEG in 15 of the 18 patients in whom it was lateralized and with the interictal lateralization in 14 of 16. Surface reconstructions were of comparable quality in the two cohorts (mean U-Net Dice 0.77 to 0.79 per hemisphere; Supplementary Figs. S5 and S6), and segmentation agreement did not differ between the sclerotic and the contralateral hippocampus (Dice 0.779 versus 0.777; paired *t, P* = 0.75).

**Table 1.** Demographic and clinical characteristics of the MTLE-HS cohort and of the normative asymmetry sample. Values are mean (SD) with the number of participants with available data in brackets. Clinical variables were available for a subset of patients. HS-left and HS-right, patients with left and right HS; FIAS, focal impaired-awareness seizures.

|  | MTLE-HS, all | HS-left | HS-right | Cam-CAN |
|---|---|---|---|---|
| N | 121 | 73 | 48 | 124 |
| Age, years | 36.9 (10.2) [n = 64] | 36.1 (8.5) [n = 38] | 38.0 (12.4) [n = 26] | 36.9 (10.6) [n = 124] |
| Female | 34 (53.1%) [n = 64] | 23 (60.5%) [n = 38] | 11 (42.3%) [n = 26] | 65 (52.4%) [n = 124] |
| Age at onset, years | 12.4 (10.3) [n = 39] | 12.1 (10.4) [n = 20] | 12.7 (10.6) [n = 19] | – |
| Disease duration, years | 22.3 (10.6) [n = 45] | 21.2 (11.3) [n = 26] | 23.8 (9.7) [n = 19] | – |
| FIAS per month | 12.4 (23.6) [n = 62] | 14.9 (29.5) [n = 38] | 8.5 (7.1) [n = 24] | – |

### Thinning and reduced gyrification occupy partly distinct territories

Compared with the contralateral hippocampus, the sclerotic hippocampus showed a thickness difference in 40.5% of vertices after TFCE family-wise correction, almost all of them thinner (39.5%; thicker in 1.0%, mainly in CA2), and was less gyrified in 67.3% (37.8% and 61.9% after additional Bonferroni correction across the three features; Fig. 1A,B). The two effects were distributed differently over the sheet. Thinning formed a continuous band over CA4 and CA3 along the whole anterior-posterior axis, with a second focus in anterior and mid CA1; reduced gyrification was concentrated in the middle third of CA1, CA2 and the subiculum along the anterior-posterior axis and was small in CA4. Vertices significant for both features covered 22.4% of the sheet, whereas 18.1% were significant for thickness only and 44.9% for gyrification only (Fig. 1C). This overlap was smaller than expected from the size of the two territories alone: against 1,000 toroidal-shift surrogates of the thickness map, which preserve its spatial autocorrelation on the unfolded grid, the expected overlap was 27.1% (95% interval 22.8 to 31.2%; *P* = 0.012). The vertex-wise effect sizes of the two features showed a weak negative correlation (*r* = *−* 0.21) that lay inside the surrogate interval (*−* 0.23 to +0.22; *P* = 0.082; Fig. 1D,E). The dissociation hypothesis was therefore supported by the overlap statistic but not by the correlation statistic. Along the anterior-posterior axis, reduced gyrification peaked in the middle of the axis (deciles 5 to 7, mean paired *d* between *−* 0.42 and *−* 0.48), whereas thinning peaked in the most anterior decile (*d* = *−* 0.29) and in decile 5 (*d* = *−* 0.27) and was small in the posterior third (Fig. 1F). Curvature increased ipsilaterally in 34.7% of vertices and decreased in 7.0%, with a flat anterior-posterior profile.

**Figure 1.**
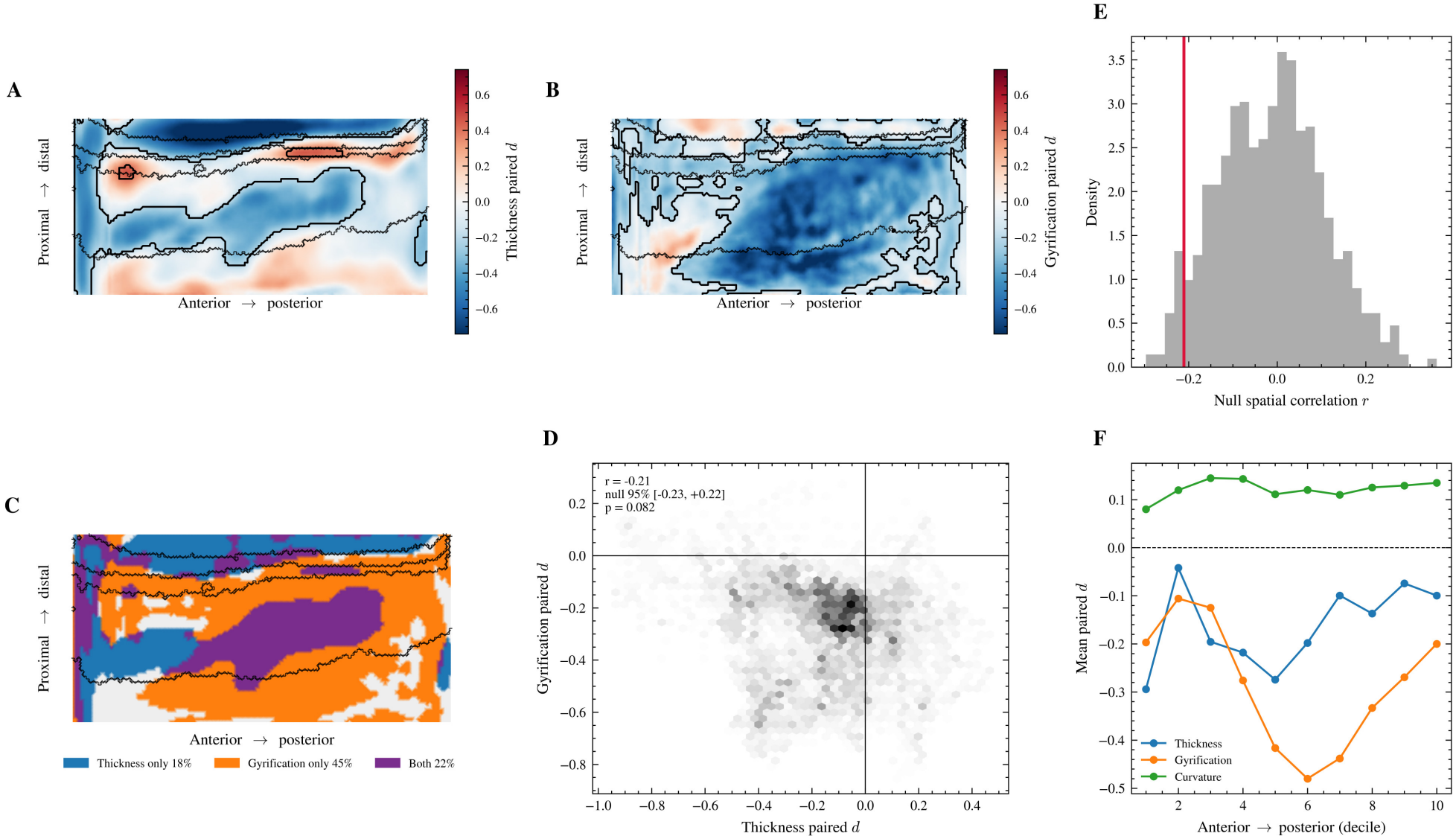
Thinning and reduced gyrification occupy partly distinct territories of the hippocampal sheet. (A) Paired Cohen’s *d* for thickness (ipsilateral minus contralateral) on the unfolded template, anterior on the left, subiculum at the bottom and CA4 at the top; negative values (blue) mean that the sclerotic hippocampus is thinner than the contralateral one. Black contour, TFCE family-wise error rate (FWER) *<* 0.05; thin lines, subfield borders. (B) The same for gyrification, on the same colour scale; blue, less gyrified on the sclerotic side. (C) Territories of FWER-significant vertices: thickness only (blue), gyrification only (orange), both (purple). (D) Vertex-wise relation between the two effect-size maps (hexagonal binning), with the observed spatial correlation, its toroidal-shift null interval and *P* value; the correlation is weak and not significant against the spatial null. (E) Null distribution of the spatial correlation from 1,000 surrogates of the thickness map that preserve its autocorrelation on the unfolded grid; red line, observed value. (F) Mean paired *d* per anterior-posterior decile for the three features.

### Subfield gradients of thickness, gyrification and curvature

At the subfield level the two features ranked the subfields in largely opposite order (Fig. 2A,B; Table 2). Thinning was largest in CA4 (*−* 10.5%, paired *d* = *−* 0.92, bias-corrected and accelerated 95% CI *−* 1.11 to *−* 0.69), followed by CA3 (*−* 6.5%, *d* = *−* 0.52) and CA1 (*−* 3.7%, *d* = *−* 0.61), with no clear change in the subiculum or CA2. Reduced gyrification was largest in CA1 (*−* 9.3%, *d* = *−* 1.01, 95% CI *−* 1.23 to *−* 0.74), followed by the subiculum (*−* 6.6%, *d* = *−* 0.88) and CA2 (*−* 7.7%, *d* = *−* 0.83), and smallest in CA3 (*−* 5.1%, *d* = *−* 0.54) and CA4 (*−* 2.5%, *d* = *−* 0.37). In the hierarchical model, the posterior probability that CA4 loses more thickness than CA1 was 0.97, and the probability that CA1 loses more gyrification than CA4 was *>* 0.999 (Fig. 2C). The complete orderings specified in advance (CA4 *>* CA3 *>* CA1 *>* subiculum *>* CA2 for thinning; CA1 *>* CA2 *>* subiculum *>* CA3 *>* CA4 for reduced gyrification) had posterior probabilities of only 0.16 and 0.22, mainly because two pairs that were consecutive in the predicted orderings could not be separated: CA1 versus CA3 for thickness (probability 0.75 that CA1 loses more, against the predicted order) and the subiculum versus CA2 for gyrification (probability 0.63 that the subiculum loses more, also against the predicted order). On the percent-change scale, by contrast, the point estimates followed both predicted orderings exactly (Table 2); the two inversions arise only on the standardized scale, which also depends on the between-patient variability of each subfield. The rank correlation between the predicted and the posterior orderings was positive in more than 99.9% of draws (mean Spearman *ρ* = 0.88 for thickness and 0.85 for gyrification).

**Table 2.** Subfield-level ipsilateral versus contralateral effects (N = 121) and normative asymmetry. Change is the within-subject percent change for thickness and gyrification and the absolute paired difference (mm^−1^) for the signed curvature, with bootstrap 95% CI; *d* is the paired Cohen’s *d* with BCa 95% CI; *P* (|*d* |*>* 0.5) is the posterior probability from the hierarchical model. *z*_asym_ is the mean normative asymmetry *z* of the patients’ asymmetry index against the Cam-CAN asymmetry oriented to the same side, with the percentage of subfield vertices significant after two-sample TFCE FWER correction in parentheses; it is undefined for the signed curvature. HS-left and HS-right, patients with left and right HS; negative values mean lower on the sclerotic side (sign conventions in Methods).

|  | Change [95% CI] | *d* [95% CI] | *P*(\|*d*\| > 0.5) | *z*<sub>asym</sub> HS-left (% sig.) | *z*<sub>asym</sub> HS-right (% sig.) |
|---|---|---|---|---|---|
| *Thickness* |  |  |  |  |  |
| Sub | +0.4 [-1.2, +2.0] | +0.01 [-0.17, +0.19] | 0.00 | +0.01 (1) | -0.15 (5) |
| CA1 | -3.7 [-4.8, -2.6] | -0.61 [-0.79, -0.42] | 0.86 | -0.21 (4) | -0.39 (45) |
| CA2 | +1.5 [-0.8, +3.7] | +0.06 [-0.13, +0.23] | 0.00 | +0.29 (8) | -0.02 (26) |
| CA3 | -6.5 [-8.9, -4.1] | -0.52 [-0.71, -0.34] | 0.55 | -0.19 (22) | -0.60 (41) |
| CA4 | -10.5 [-12.6, -8.5] | -0.92 [-1.11, -0.69] | 1.00 | -0.85 (70) | -1.38 (84) |
| *Gyrification* |  |  |  |  |  |
| Sub | -6.6 [-7.9, -5.3] | -0.88 [-1.10, -0.65] | 1.00 | -0.29 (41) | -0.42 (44) |
| CA1 | -9.3 [-11.0, -7.7] | -1.01 [-1.23, -0.74] | 1.00 | -0.40 (56) | -0.44 (55) |
| CA2 | -7.7 [-9.3, -6.1] | -0.83 [-1.04, -0.62] | 1.00 | -0.40 (46) | -0.22 (19) |
| CA3 | -5.1 [-6.8, -3.3] | -0.54 [-0.74, -0.33] | 0.69 | -0.34 (39) | -0.11 (5) |
| CA4 | -2.5 [-3.9, -1.2] | -0.37 [-0.57, -0.15] | 0.11 | -0.21 (38) | +0.04 (0) |
| *Curvature* |  |  |  |  |  |
| Sub | -0.004 [-0.007, -0.002] | -0.30 [-0.46, -0.12] | 0.01 | – | – |
| CA1 | +0.017 [+0.014, +0.020] | +0.95 [+0.76, +1.13] | 1.00 | – | – |
| CA2 | +0.042 [+0.032, +0.053] | +0.72 [+0.52, +0.92] | 0.98 | – | – |
| CA3 | +0.051 [+0.039, +0.064] | +0.74 [+0.55, +0.94] | 0.98 | – | – |
| CA4 | +0.045 [+0.033, +0.058] | +0.62 [+0.45, +0.76] | 0.86 | – | – |

**Figure 2.**
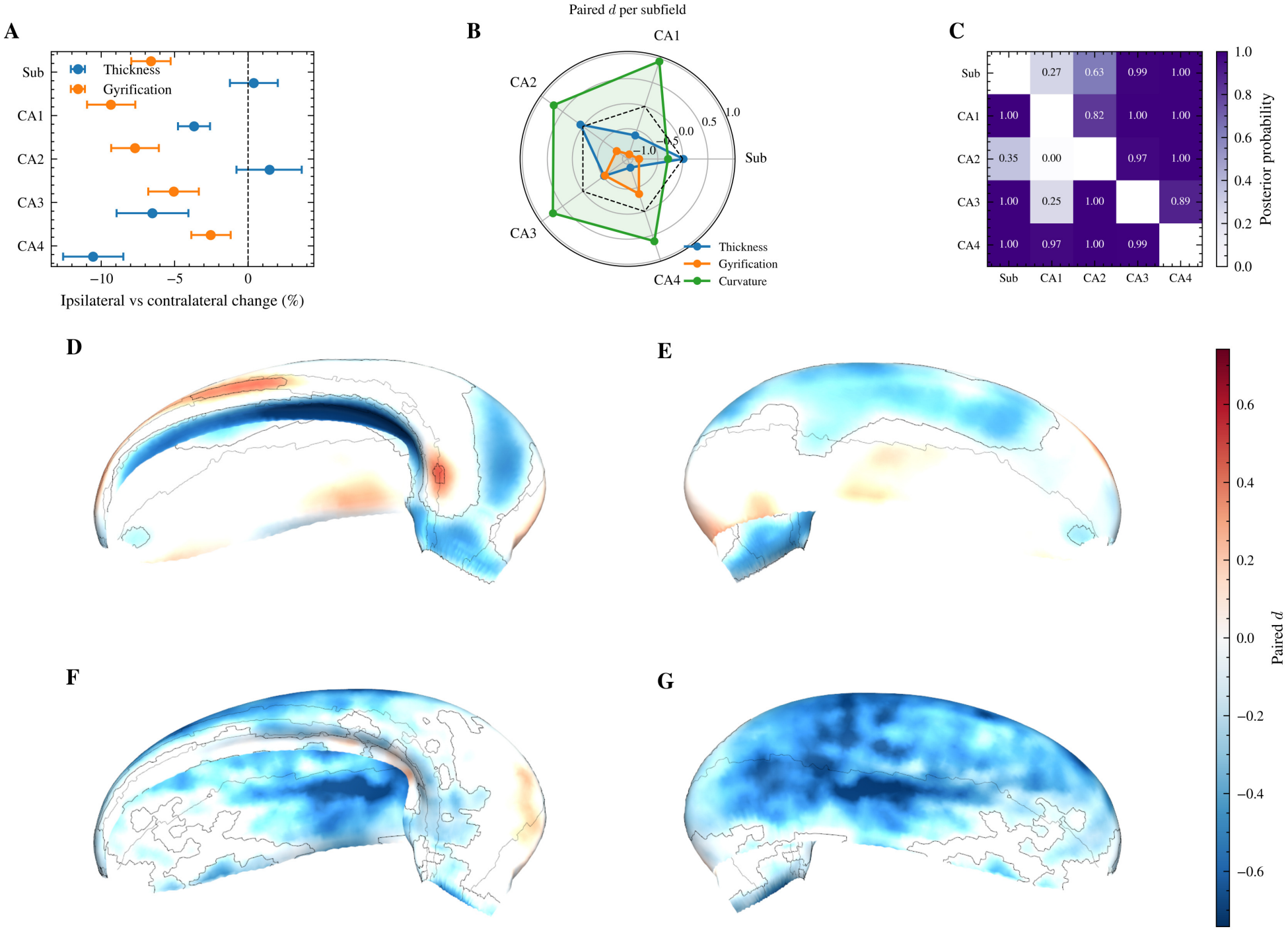
Subfield profiles of thickness, gyrification and curvature change in the sclerotic hippocampus. (A) Within-subject percent change (ipsilateral versus contralateral) per subfield for thickness and gyrification, with bootstrap 95% CI; curvature is a signed quantity and is shown only as *d*. (B) Paired *d* per subfield for the three features in polar form. The radial axis runs from *d* = −1.0 at the centre to *d* = +1.0 at the outer ring, and the dashed polygon marks *d* = 0: points inside it are reductions on the sclerotic side and points outside it are increases. Because *d* is standardized, the three features share one scale although their units differ; the panel compares their subfield profiles, not their physical magnitudes. (C) Posterior probability from the hierarchical model that the row subfield loses more than the column subfield; lower triangle, thickness; upper triangle, gyrification. (D, E) Thickness paired *d* on the group-average folded surface (Procrustes mean of the contralateral hemispheres), dorsal and ventral views; black contour, FWER < 0.05; thin lines, subfield borders. (F, G) Gyrification paired *d*, same views. D to G share the colour scale on the right; blue, lower on the sclerotic side.

The gradient hypothesis was therefore supported for its central contrast, CA4 against CA1, and by the ordering of the percent changes, whereas the full orderings did not reach a high posterior probability on the standardized scale (posteriors in Supplementary Fig. S7). All chains converged (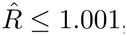 bulk effective sample size *>* 16,000, no divergent transitions).

Curvature increased ipsilaterally in all subfields except the subiculum, where it decreased (*d* = *−*0.30, 95% CI *−*0.46 to *−*0.12). The increase was largest in CA1 (*d* = +0.95, 95% CI +0.76 to +1.13; posterior probability of |*d*| *>* 0.8 of 0.91) and similar in CA3, CA2 and CA4 (*d* = +0.74, +0.72 and +0.62). Because mean curvature is signed, the same increase does not mean the same change everywhere: in CA1, CA2 and CA3, where the contralateral curvature was positive, it reflects tighter bending, whereas in CA4, where it was negative (*−*0.066 mm^*−*1^), it reflects a reduction of its magnitude (to −0.020 mm^−1^), that is, a flatter surface. The curvature hypothesis, which predicted the largest increase in CA4, was not supported: the posterior probability that the increase in CA1 exceeds that in CA4 was 0.99. At the vertex level, 70 to 80% of the vertices of CA2, CA3 and CA4 and 33% of those of CA1 showed a significant curvature increase, and fewer than 2% of the vertices of these subfields showed a decrease (Supplementary Table S1). On the group-average folded surface, thinning appeared as a narrow band along the CA4/CA3 fold, whereas reduced gyrification extended over the CA1 and subicular surface (Fig. 2D-G).

### Patient asymmetry against normative asymmetry

Hippocampi in the normative sample were not symmetric. In Cam-CAN the left CA3, CA2 and CA4 were thinner than the right (mean asymmetry index −0.098, −0.076 and −0.046), whereas gyrification asymmetry was close to zero in every subfield (Fig. 3C,F). Taking this baseline into account had different consequences according to the side of sclerosis (Fig. 3A,B,D,E, Fig. 4; Table 2). Relative to Cam-CAN oriented to the same side, thickness asymmetry differed from the normative asymmetry in 10.9% of vertices in left MTLE-HS and in 35.0% in right MTLE-HS.

**Figure 3.**
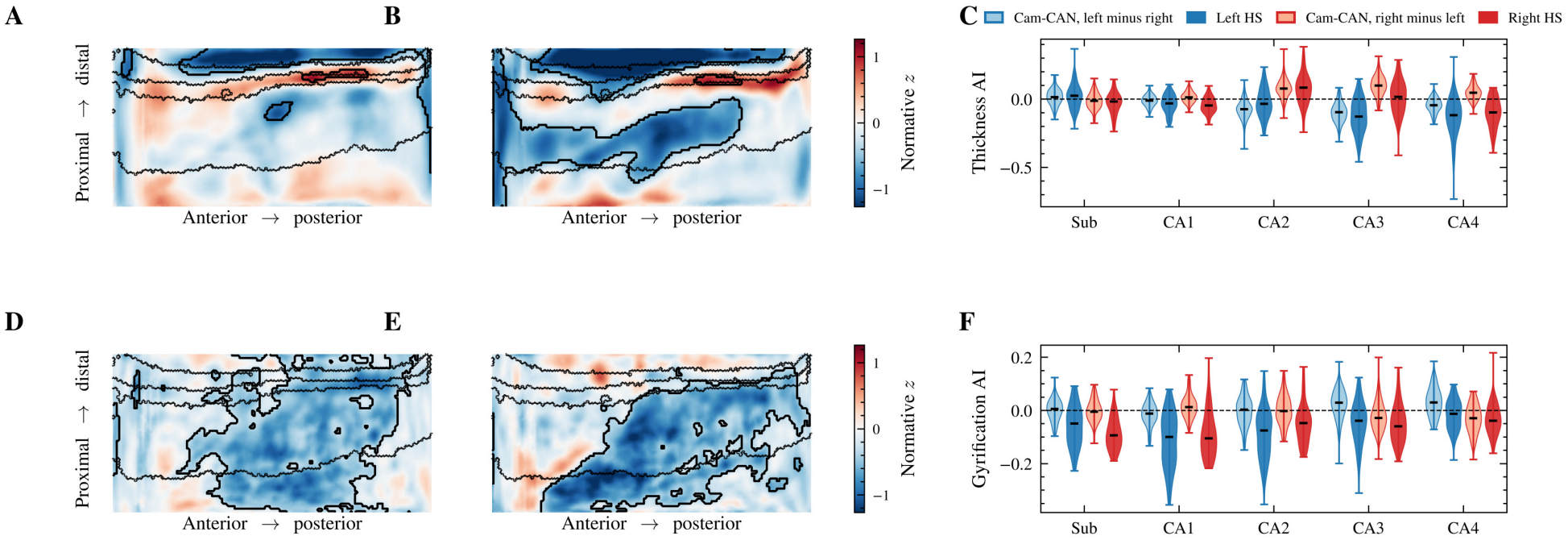
Patient asymmetry compared with the left-right asymmetry of healthy hippocampi. The asymmetry index is AI = 2(*x*_ipsi_ − *x*_contra_)*/*(*x*_ipsi_ + *x*_contra_) in patients; in Cam-CAN it is computed with the hemisphere on the side of the lesion under study in place of *x*_ipsi_ (left minus right for comparison with left MTLE-HS, right minus left for right MTLE-HS). A negative AI therefore means a lower value on the side of the lesion. The normative asymmetry *z* is the patient AI minus the mean Cam-CAN AI, divided by the Cam-CAN SD: *z <* 0 (blue) means that the side of the lesion is lower than expected from healthy asymmetry, and *z >* 0 (red) that it is higher. (A) Thickness, group mean *z* of left MTLE-HS on the unfolded template (anterior on the left, subiculum at the bottom); contour, two-sample TFCE FWER *<* 0.05; thin lines, subfield borders. (B) Thickness, right MTLE-HS. (C) Thickness AI per subfield; for each subfield, from left to right: Cam-CAN oriented left minus right (pale blue), left MTLE-HS (blue), Cam-CAN oriented right minus left (pale red), right MTLE-HS (red); black bar, median; whiskers, range. (D, E) Gyrification, left and right MTLE-HS. (F) Gyrification AI, same layout as C. The four maps share one colour scale.

**Figure 4.**
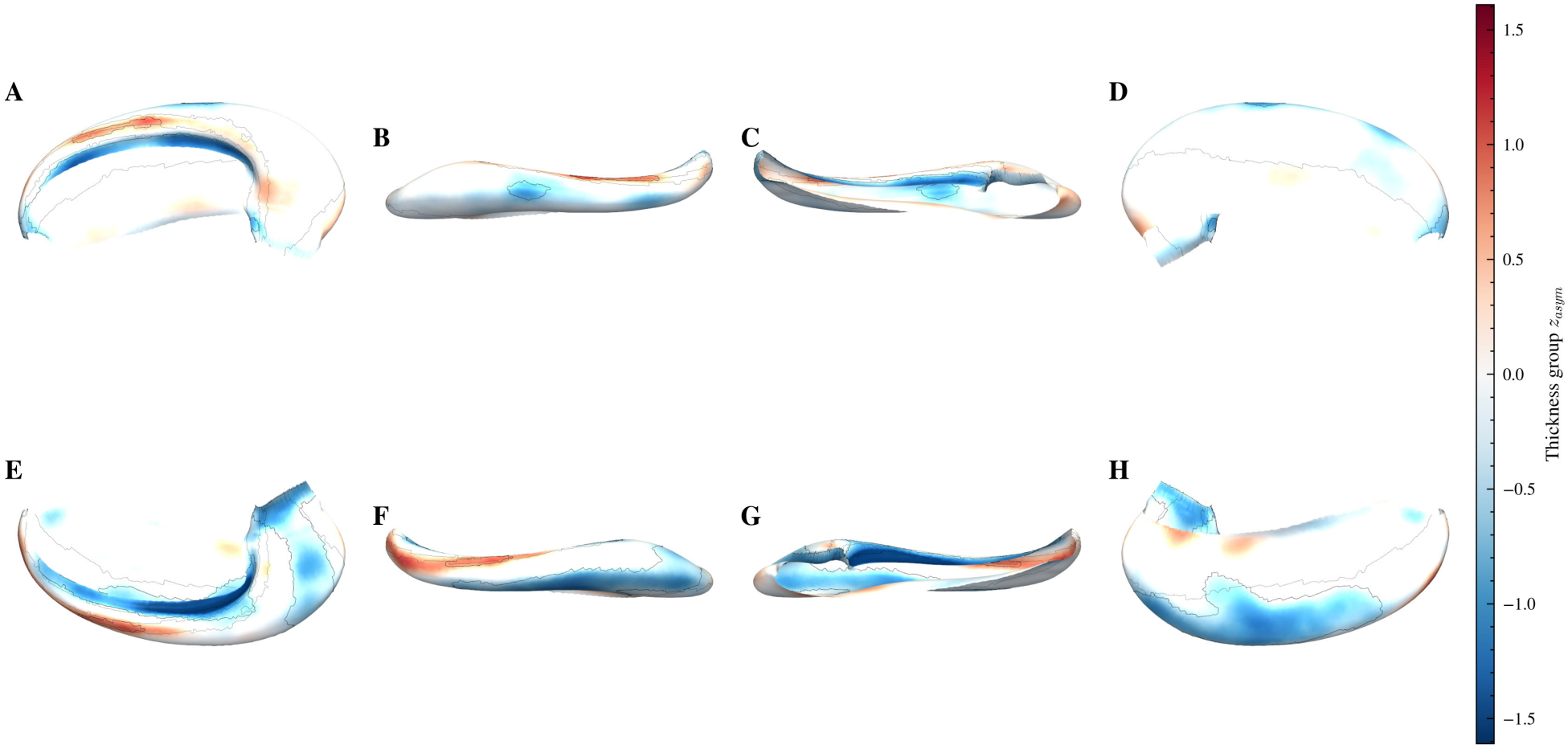
Side-dependent reading of thickness asymmetry against the normative reference. Group mean normative asymmetry *z* of thickness for left MTLE-HS (*n* = 73; A to D) and right MTLE-HS (*n* = 48; E to H), rendered on the group-average folded hippocampus (Procrustes mean of the contralateral hemispheres, mirrored for right MTLE-HS) in dorsal, lateral, medial and ventral views, on one colour scale; blue, thinner on the side of the lesion than expected from healthy asymmetry (sign convention as in Fig. 3). Black contour, two-sample TFCE FWER *<* 0.05; thin lines, subfield borders. The CA4 band is present on both sides, whereas the CA3 band is apparent mainly on the right, where the physiological asymmetry (thinner left CA3) runs opposite to the lesion.

In CA3, the paired analysis showed a loss only in left MTLE-HS (mean vertex-wise paired *d* = −0.53, against 0.00 on the right). In asymmetry-index units, the mean CA3 index of left MTLE-HS (−0.123) was largely matched by the normative index oriented to the left (−0.098), leaving an excess of −0.025 (*z* = −0.19; 22% of CA3 vertices significant), whereas the index of right MTLE-HS (+0.010) lay below the normative index oriented to the right (+0.098), an excess of −0.088 (*z* = −0.60; 41% of vertices). CA4 fell below the normative asymmetry on both sides (*z* = −0.85 and −1.38; 70% and 84% of vertices) and was the subfield in which the paired and the normative readings agreed most closely. Paired effects computed separately for each side are listed in Supplementary Table S2 and shown in Supplementary Figs. S1 to S3; Supplementary Fig. S4 shows the normative *z* of gyrification on the folded surface. Gyrification asymmetry differed from the normative asymmetry in 47.6% (left) and 39.3% (right) of vertices, with a similar mean *z* on both sides (−0.35 and −0.34) and the same CA1-led subfield profile (*z* = −0.40 and −0.44 in CA1); the main side difference was the absence of a CA3/CA4 gyrification deficit in right MTLE-HS. The excess-asymmetry hypothesis was therefore supported for CA4 thinning and for reduced gyrification, but not uniformly across the sheet. At the individual level (examples in Supplementary Fig. S8), 69% of patients had a mean thickness *z* below zero, 83% a mean gyrification *z* below zero and 60% both; the median patient had 9.7% of thickness vertices and 6.6% of gyrification vertices below *z* = −2. Adjusting the normative reference for age and sex changed the individual *z*-maps little (median vertex-wise correlation between crude and adjusted maps 0.99; mean absolute change 0.1 SD).

### Lateralization: surface morphometry against subfield volumetry

Table 3 and Fig. 5A-C summarize the lateralization benchmark. For deciding whether a given hippocampus is the sclerotic one (242 hemispheres, folds grouped by patient), subfield means of the three surface features (Morph-SF) reached an out-of-fold AUC of 0.837 against 0.799 for FreeSurfer subfield volumetry (Vol-FS), with a one-sided 95% lower bound of the difference above zero (+0.005), and vertex-wise features (Morph-Vx) reached 0.826 (lower bound −0.013). For deciding the side of sclerosis at the patient level, volumetry reached a numerically higher AUC (0.972) than Morph-SF (0.954). Morph-SF met the primary non-inferiority criterion, although its lower bound (−0.049) lay close to the margin of −0.05. Morph-Vx reached 0.915 with a lower bound of −0.101, so its non-inferiority was not shown at either margin. The non-inferiority hypothesis was therefore supported for subfield-averaged surface features and not for vertex-wise features at the patient level. Model selection favoured radial-basis support vector machines in 22 of the 30 outer folds, with inner-fold AUCs that closely matched the pooled out-of-fold values (Supplementary Table S3).

**Table 3.** Non-inferiority of surface morphometry against FreeSurfer subfield volumetry for lateralization. AUC values are out-of-fold from nested cross-validation grouped by patient. The lower bound is the smaller of the one-sided 95% DeLong bound and the 5th percentile of the patient-level bootstrap of ΔAUC; non-inferiority requires the lower bound to exceed −0.05 (primary margin) or −0.10 (secondary margin), and superiority requires it to exceed 0; not shown, the lower bound lies below both margins, so non-inferiority could not be established (this is not evidence of inferiority). Vol-FS, FreeSurfer subfield volumes normalized by intracranial volume; Morph-SF, subfield means of the three surface features; Morph-Vx, vertex-wise surface features with PCA fitted inside the cross-validation.

| Comparison | AUC (new) | AUC (reference) | ΔAUC | Lower bound | Verdict |
|---|---|---|---|---|---|
| *Hemisphere: sclerotic vs non-sclerotic* |  |  |  |  |  |
| Morph-SF vs Vol-FS | 0.837 | 0.799 | +0.037 | +0.005 | superior |
| Morph-Vx vs Vol-FS | 0.826 | 0.799 | +0.027 | -0.013 | non-inferior (0.05) |
| Morph-Vx vs Morph-SF | 0.826 | 0.837 | -0.011 | -0.035 | non-inferior (0.05) |
| *Patient: side of sclerosis* |  |  |  |  |  |
| Morph-SF vs Vol-FS | 0.954 | 0.972 | -0.019 | -0.049 | non-inferior (0.05) |
| Morph-Vx vs Vol-FS | 0.915 | 0.972 | -0.057 | -0.101 | not shown |
| Morph-Vx vs Morph-SF | 0.915 | 0.954 | -0.039 | -0.071 | non-inferior (0.10) |

**Figure 5.**
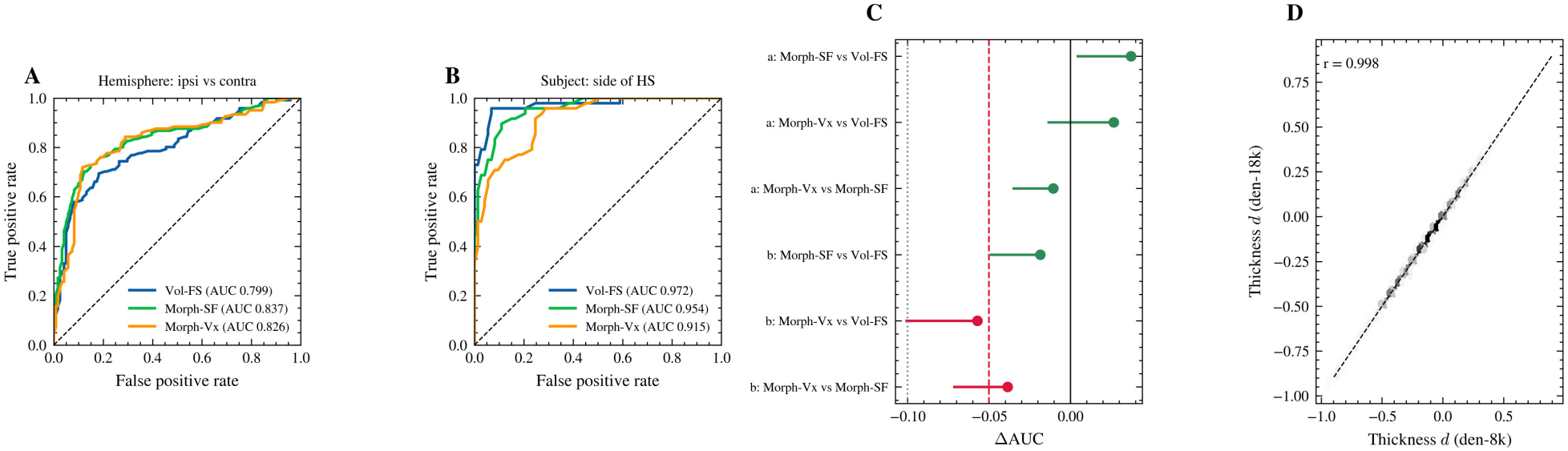
Lateralization performance of surface morphometry and subfield volumetry, and stability of the effect maps across surface densities. (A) Out-of-fold ROC curves for identifying the sclerotic hippocampus (hemisphere level). (B) Out-of-fold ROC curves for lateralizing the patient (patient level). (C) ΔAUC of each comparison with its one-sided 95% lower bound; prefix a, hemisphere task; prefix b, patient task. Green, lower bound above the primary margin (non-inferior); red, lower bound below the primary margin (non-inferiority not shown at that margin). Dashed red line, primary margin (−0.05); dotted grey line, secondary margin (−0.10); solid line, no difference. Vol-FS, FreeSurfer subfield volumes; Morph-SF, subfield means of the three surface features; Morph-Vx, vertex-wise surface features. (D) Vertex-wise thickness paired *d* at den-8k against den-18k after resampling in unfolded space; dashed line, identity.

### Robustness and sensitivity analyses

The paired effect maps were very similar across surface densities: after resampling the den-18k maps to the den-8k template in unfolded space, vertex-wise correlations were 0.998 for thickness, 0.997 for gyrification and 0.996 for curvature, and Lin’s concordance of the subfield means of the *d* maps was 1.00 for all three features (Fig. 5D; Supplementary Table S6 and Fig. S9). Redefining the side of sclerosis from a single feature reduced the effects of the other feature: with the side taken from mean gyrification alone (82.6% agreement with the study side), the CA4 thinning effect fell from *d* = *−*0.92 to *−*0.72; with the side taken from mean thickness alone (76.9% agreement), the CA1 gyrification effect fell from *−*1.01 to *−*0.51, and CA1 and the subiculum remained the subfields with the largest reduction (Supplementary Table S4). The side derived from FreeSurfer hippocampal volume agreed with the study side in 91.7% of patients and reproduced all subfield effects to within 0.17 in *d*. In the 15 patients whose ictal-onset lateralization on video-EEG was concordant with the study side, every subfield effect kept its sign and most effects were larger, but the subfield gradients of the full cohort were not reproduced: thinning was largest in CA1 (*d* = *−*1.24) rather than in CA4 (*−* 0.82) and CA3 (*−* 0.26), and reduced gyrification was of similar size in all subfields (*d* from *−*1.03 to *−*1.23; Supplementary Table S5). With 15 patients the standard error of each *d* is close to 0.3, so these differences are imprecise. Spearman correlations between the subfield asymmetry *z*-scores and age, age at onset, disease duration and seizure frequency did not survive false-discovery-rate correction (40 tests, Supplementary Table S7; smallest raw *P* = 0.025, for gyrification of CA1 against age at onset, *ρ* = 0.36, *n* = 39).

## Discussion

Within the sclerotic hippocampus, thinning and reduced gyrification were distributed over partly distinct territories of the sheet: their overlap was smaller than expected from the size of the two territories, although their effect maps were only weakly, and not significantly, anticorrelated. The two features also ranked the subfields differently in their central contrast, with thinning largest in CA4 and reduced gyrification largest in CA1, whereas the complete orderings specified in advance were not confirmed. Finally, the healthy hippocampus was itself asymmetric in a subfield-specific way, and taking this asymmetry into account changed the reading of the lesion according to its side. Subfield-averaged surface features lateralized HS with a performance comparable to that of FreeSurfer subfield volumetry. Together, these results support describing HS by several partly distinct morphometric features of the hippocampal sheet in addition to overall tissue loss. They do not, by themselves, identify the tissue changes that underlie each feature.

Previous surface-based studies showed that the sclerotic hippocampus is thinner, less gyrified and more curved when these features are averaged over the structure [9], and that vertex-wise reductions of thickness and gyrification in temporal lobe epilepsy concentrate in CA1 and CA4 [8]; shape-based studies located the largest deformation in CA1 [10-12]. The present data add a direct comparison of the two features within the same hippocampi, which shows that they do not simply co-localize. One possible reading of this dissociation draws on histopathology, although no tissue was available from these patients and the correspondence was not tested. Neuronal loss is most severe in CA1 and CA4 in ILAE type 1 HS, predominates in CA1 in type 2 and is largely confined to CA4 in type 3 [3]. A lamina that loses neurons might become thinner, and the CA4-led thinning observed here would be compatible with the CA4 component of types 1 and 3. The CA1 component of type 1, however, appeared in our data mainly as reduced gyrification and less as thinning, so a direct mapping from neuronal loss to thickness would not account for the whole pattern. Gyrification, the local ratio of folded to unfolded surface area, indexes the folding of the sheet, which is most pronounced in the digitations of the anterior hippocampus, and loss of these digitations is an established radiological sign of HS [16]. In our data, however, the gyrification deficit peaked in the middle of the unfolded anterior-posterior axis rather than at its anterior end, so it is not confined to the most digitated portion of the sheet. Reduced folding in CA1 and the subiculum with little change in CA4 is compatible with the hypothesis that, in these subfields, sclerosis alters the folded configuration of the sheet more than its laminar width. The BigBrain analysis in which subfield boundaries could be recovered from laminar and morphological features [7] supports treating folding and laminar width as distinct sources of information, but it does not show which tissue change reduces folding in HS. Because the unfolded reference is fixed, reduced gyrification can also reflect tangential shrinkage of the sheet rather than unfolding in the strict sense, so the dissociation can equally be described as radial (thickness) versus tangential (area) change. A related divergence between atypical asymmetry and atrophy has been described for the cortex in temporal lobe epilepsy [17]. Because these are group maps, they also cannot tell whether both changes coexist in each patient or whether different patients, possibly with different ILAE subtypes, contribute mainly to one or the other; the subtype of resected tissue would be needed to separate these possibilities.

The evidence for the gradient hypothesis is of a similar kind. The contrast between CA4 and CA1 was clear for both features, but the probabilities of the complete orderings were low, mainly because two pairs of subfields with similar effects could not be separated. On the percent-change scale the point estimates followed both predicted orderings, but the probabilistic test on the standardized scale did not separate every pair, so the data support opposite peaks of the two features more firmly than a full subfield hierarchy. The subfields themselves are regions of an atlas defined on the unfolded sheet [6] and transferred to each patient through the intrinsic coordinates; they are not boundaries traced in that patient, and the assignment of an effect near a border depends on the accuracy of the unfolding. Volumetric subfield segmentations face a related difficulty in a sharper form: subfield volumes segmented from T1-weighted images share a large common size component, which limits the attribution of an effect to a single subfield even when the effect itself is detected [18]. Surface features are measured vertex by vertex on a common sheet and summarized by subfield only afterwards, which is one reason to examine them alongside volumes.

The curvature results were not those we predicted. We had expected the largest increase in CA4, but it was largest in CA1, with CA2 to CA4 following and a small decrease in the subiculum, so the curvature hypothesis was not supported as formulated. In CA1, an increase in mean curvature of a sheet that has lost area would be consistent with a tighter fold, and CA1 is the region where deformation-based mapping has repeatedly found the largest inward displacement of the sclerotic hippocampus [10, 11]. This reading does not apply to CA4, where the contralateral surface is concave and the signed increase corresponds to flattening; the curvature change therefore differs in kind as well as in size between CA1 and CA4. Because this regional pattern was not predicted, we regard the CA1 curvature increase as a hypothesis generated by the present data, to be examined against ILAE subtype in resected tissue rather than as an established feature of HS.

The normative reference helped to characterize which components of hippocampal asymmetry exceeded the healthy range, and it showed that physiological asymmetry influenced the reading of HS differently according to the side of the lesion. The departure from the normative range was not uniform: it was clear for CA4 thinning and for reduced gyrification, depended on the side of the lesion for CA1 and CA3 thinning, and was present in most but not all patients. Healthy hippocampi are known to be asymmetric, and hippocampal volume asymmetry is partly heritable [13]; structural asymmetry also varies across cortical regions [14]. In our normative sample, the left CA3 and CA4 were thinner than the right; whether this difference is anatomical or partly introduced by the processing was not tested here, and processing mirrored images would settle it. Because the paired ipsilateral-contralateral contrast does not account for this baseline, the same CA3 deficit can look different on the two sides: in left HS part of the paired loss may be physiological and becomes smaller against the reference, whereas in right HS a paired difference close to zero may conceal a deficit that becomes apparent against the reference (Fig. 4). CA4 thinning and reduced gyrification were seen with both readings and therefore appear least dependent on the choice of reference. This raises the possibility that asymmetry indices, which are widely used to lateralize temporal lobe epilepsy, carry a side-dependent bias whenever the underlying feature is asymmetric in health, and a normative asymmetry map offers one way to account for it. Our data do not show that conventional indices produce lateralization errors; testing this would require a design aimed at that question.

For identifying the sclerotic hippocampus, subfield means of thickness, gyrification and curvature performed somewhat better than FreeSurfer subfield volumes, and vertex-wise features were non-inferior. For patient-level lateralization, volumetry showed a numerically higher AUC than subfield surface means (0.972 versus 0.954). Subfield surface means met the pre-specified non-inferiority criterion, but their lower bound (*−*0.049) was close to the *−*0.05 margin, so the finding supports comparable performance with some caution. Two features of the design bear on this comparison. FreeSurfer subfields at 1.5 T and about 1 mm resolution have known limitations in anatomical fidelity [19, 20], so the volumetric reference may not represent the best achievable volumetry. Conversely, the study side was assigned partly on hippocampal atrophy, which may favour volume-based features in the benchmark. The lower patient-level performance of vertex-wise features may partly reflect the high ratio of features to patients (24,576 features for 121 patients), despite dimensionality reduction within the cross-validation; larger cohorts would be needed to determine whether this representation adds information for lateralization.

The null and sensitivity results are also limited. No correlation with age at onset, disease duration or seizure frequency survived correction. The absence of such associations is compatible with the possibility that part of the morphological change is established early in the course of the disease [3], and with reports that progressive change in focal epilepsy is mostly neocortical and modest in size [21]. It does not, however, determine the origin of these changes or exclude progression, because the design was cross-sectional, clinical data were available only in subsets of 39 to 64 patients, and the power to detect modest correlations was limited. Redefining the side from a single feature reduced the effects of the other feature, whereas the side defined by volume reproduced all effects. This is compatible with thickness and gyrification carrying partly distinct information about the side of sclerosis, but it does not demonstrate their independence, since any misassignment of side dilutes all paired effects. In the 15 patients with concordant video-EEG, every effect kept its sign and most were larger, but neither subfield gradient was reproduced; with a standard error close to 0.3 per effect, this subset can neither confirm nor refute the gradients of the full cohort.

Several of these observations could be tested directly: reduced CA1 gyrification and CA4 thinning against ILAE subtype, granule cell dispersion and surgical outcome, and the individual normative *z*-maps as a detector for radiologically negative HS [9], once their specificity has been established in healthy individuals.

The main limitation of this study is field strength. Patient images were acquired at 1.5 T, at which the stratum radiatum lacunosum moleculare, the internal landmark that HippUnfold uses to place the inner surface of the sheet, has low contrast on T1-weighted images. Loss of internal architecture is itself a feature of HS [1], so this landmark may be delineated less accurately in the sclerotic than in the contralateral hippocampus, a difference that would act on the paired contrast itself. Segmentation agreement did not differ between the sclerotic and the contralateral hippocampus, which argues against a gross failure on the sclerotic side, but this agreement is a consistency metric rather than a measure of accuracy, and neither it nor the robustness of the maps to mesh density excludes such a bias. The normative sample was acquired at 3 T with a different sequence; the asymmetry index cancels a scanner effect that acts equally on both hemispheres, but not one that changes the measured magnitude of asymmetry. Replication with patient images acquired at higher field strength would address both points.

In summary, on the surface of the unfolded hippocampus HS was associated with at least three partly distinct changes: thinning that predominated in CA4 and CA3, reduced folding that predominated in CA1 and the subiculum, and increased curvature that was largest in CA1. These changes were distributed differently over the sheet, and their side-specific reading depended on the physiological asymmetry of the healthy hippocampus. Surface morphometry also provided a subfield-resolved description of HS and, when features were summarized by subfield, achieved patient-level lateralization performance comparable to FreeSurfer subfield volumetry. The less conclusive performance of vertex-wise features shows that the way surface features are represented matters when their potential for lateralization is evaluated.

## Methods

### Study design

Each hippocampus was reconstructed as a folded laminar sheet with HippUnfold, which assigns every vertex a position in an intrinsic anterior-posterior and proximal-distal coordinate system, so that hippocampi from both cohorts and both hemispheres can be compared vertex by vertex [5, 6]. Three native features were measured at every vertex of this common sheet: thickness, gyrification and mean curvature. The five subfields of the multihist7 atlas (subiculum, CA1, CA2, CA3, CA4) are regions of the same sheet, so subfield summaries are averages of the vertex-wise maps rather than separate segmentations.

The analysis had two tiers. The first was entirely within patients: the hippocampus ipsilateral to the HS was compared with the contralateral one, vertex by vertex, in a paired design. This tier addressed the dissociation hypothesis (thickness and gyrification effects occupy partly distinct territories of the sheet), the gradient hypothesis (thinning is largest in CA4 and reduced gyrification in CA1) and the secondary curvature hypothesis (the curvature increase is largest in CA4). The second tier compared patients with healthy adults, but not on raw values. Because the two cohorts were acquired at different field strengths and sites, site coincided with group, and harmonization cannot readily separate a scanner effect from a disease effect in this situation [15]. Between-cohort comparisons were therefore made on a within-subject asymmetry index, which is invariant to a multiplicative scanner effect acting equally on both hemispheres, and the healthy cohort served only as a normative reference for that asymmetry (excess-asymmetry hypothesis). A third block compared surface features with FreeSurfer subfield volumetry for lateralizing the sclerosis, again within the patient cohort (non-inferiority hypothesis). Hypotheses, feature sets, subfield orderings, non-inferiority margins and analysis parameters were fixed before the analyses reported here were run. Procedural detail for every step is given in Supplementary Annex A.

### Participants

Adults with drug-resistant mesial temporal lobe epilepsy and unilateral HS were drawn from the epilepsy surgery program of the Centro de Epilepsia de Santa Catarina (CEPESC), Florianópolis, Brazil; a smaller subset of this cohort has been described previously [22]. The diagnosis and side of HS were established by consensus visual assessment of the T1-weighted and FLAIR images by three raters trained in the recognition of HS (R.W., J.C.N., R.D.), based on hippocampal atrophy, increased FLAIR signal and loss of internal architecture [1]; this side (the study side) was used throughout. The same raters also inspected the images for incomplete hippocampal inversion. Video-EEG lateralization was recorded separately and used for concordance and sensitivity analyses. Clinical variables were available for a subset of patients. Of 124 patients with complete surface reconstructions, three were excluded because their segmentation failed quality control, prompted by a low U-Net Dice coefficient or an implausibly small surface area and confirmed by visual inspection (Annex A.1), leaving 121 (73 left, 48 right HS).

Healthy adults were drawn from the Cambridge Centre for Ageing and Neuroscience (Cam-CAN) cohort [23, 24]. From the 652 participants with complete HippUnfold output, 124 were sampled with age-band by sex quotas proportional to the patients with known demographics, so that the normative sample covers the patients’ age range with the same distribution (Annex A.2). Scanner and field strength were not matched, because the normative sample enters the analysis only through within-subject asymmetry.

All methods were carried out in accordance with relevant guidelines and regulations and with the Declaration of Helsinki. The patient protocols were approved by the Ethics Committees for Human Research of the Universidade Federal de Santa Catarina (365-FR304969) and of the Hospital Governador Celso Ramos (2785315), and written informed consent was obtained from all patients. Cam-CAN data were collected with the approval of the Cambridgeshire 2 Research Ethics Committee (reference 10/H0308/50), and written informed consent was obtained from all Cam-CAN participants [23].

### MRI acquisition and image processing

Patients were scanned on a 1.5 T Philips scanner with a three-dimensional T1-weighted fast field echo sequence (voxel size 0.5*×* 1.0*×* 0.5 mm, matrix 352*×* 176, field of view 176*×* 176 mm, 512 slices of 0.5 mm, echo time 4.7 ms, flip angle 12^*°*^) [22]. Cam-CAN participants were scanned on a 3 T Siemens TIM Trio with a 1 mm isotropic MPRAGE sequence [24]. Hippocampal surfaces were reconstructed with HippUnfold 2.0.0-dev [6] at 8,192 vertices per hemisphere (den-8k, a 128*×* 64 grid in unfolded space) for all primary analyses, and at den-18k in the patient cohort for a reliability analysis. Thickness (mm), gyrification (unitless; the local ratio of folded to unfolded surface area, which is highest where the sheet is folded into digitations in the anterior hippocampus) and mean curvature (mm^*−*1^) were taken from the native HippUnfold output on the midthickness surface, and multihist7 subfield labels from the same surface; subfield values are means over the vertices of each subfield. As the clinical reference, patient images were also processed with FreeSurfer 8.2.0 [25] and its hippocampal subfield module [20]; the module’s labels were aggregated into ten regions per hemisphere and normalized by estimated intracranial volume (Annex A.3).

### Sign conventions

All paired effects are ipsilateral minus contralateral, so a negative thickness or gyrification effect means a lower value on the side of the sclerosis and a positive curvature effect an ipsilateral increase. The asymmetry index (AI) of a feature *x* at a vertex is AI = 2(*x*_ipsi_ *− x*_contra_)*/*(*x*_ipsi_ + *x*_contra_) in patients. In Cam-CAN, which has no lesion side, the same index was oriented to the side of sclerosis being examined: left minus right for comparison with left HS and right minus left for comparison with right HS. A negative AI therefore means a lower value on the side of the lesion in both cohorts. The normative asymmetry *z* is (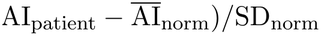, computed vertex by vertex against the oriented Cam-CAN sample, so that *z <* 0 means that the side of the lesion is lower than expected from healthy asymmetry.

### Within-patient paired analysis and spatial dissociation

For each patient and feature, the contralateral map was subtracted from the ipsilateral map and the difference maps were tested against zero with a one-sample *t* statistic enhanced by threshold-free cluster enhancement (TFCE; *E* = 0.5, *H* = 2) [26] on the mesh adjacency of the unfolded surface. Family-wise error rate (FWER) was controlled at *α* = 0.05 over 5,000 sign-flip permutations [27]; vertices are also reported at *α* = 0.05*/*3 for the three features. Vertex-wise effect size was the paired Cohen’s *d* with a bias-corrected and accelerated (BCa) 95% interval from 10,000 bootstrap resamples [28]. The dissociation hypothesis was tested with two statistics, the percentage of vertices significant for both thickness and gyrification and the correlation between their *d* maps, against 1,000 surrogates of the thickness map obtained by cyclic translation and reflection on the unfolded grid, which preserve its spatial autocorrelation (the unfolded-space analogue of spin permutations [29, 30]; Annex A.4). Anterior-posterior profiles are decile averages of the *d* maps.

### Subfield-level effects and Bayesian ordering

Subfield-level differences were summarized as the paired *d* with a BCa interval and, for thickness and gyrification, as the within-subject percent change with a bootstrap interval; the signed curvature is reported as an absolute difference. To compare subfields on a common probabilistic scale, the five paired differences of each feature were modelled in one hierarchical Bayesian model with partially pooled subfield means and subfield-specific standard deviations, in which the five subfields of a patient enter as conditionally independent observations, from which the standardized effect *d*_*k*_ = *µ*_*k*_*/σ*_*k*_ was derived (model, priors and sampler settings in Annex A.5) [31-33]. For each subfield we report the posterior median and 94% highest-density interval of *d*_*k*_ and the posterior probability that |*d*_*k*_| exceeds 0.2, 0.5 and 0.8 [34]. The orderings specified for the gradient hypothesis (CA4 *>* CA3 *>* CA1 *>* subiculum *>* CA2 for thinning; CA1 *>* CA2 *>* subiculum *>* CA3 *>* CA4 for reduced gyrification) were evaluated as the posterior probability that all consecutive inequalities hold, together with the pairwise probabilities *P* (*d*_*i*_ *< d*_*j*_); the central contrast of the hypothesis was the comparison between CA4 and CA1. The curvature hypothesis was evaluated with the same pairwise probabilities.

### Asymmetry against normative asymmetry

The asymmetry index was computed at every vertex for thickness and gyrification; curvature, which is signed and close to zero in places, was not indexed. Patients of each side were compared with the oriented normative sample by a Welch *t* statistic per vertex with TFCE and 5,000 label-shuffling permutations. The normative asymmetry *z* was averaged over patients for group maps and kept per patient for individual maps; an age- and sex-adjusted reference is described in Annex A.6.

### Lateralization benchmark

Two tasks were defined within the patient cohort: whether a given hippocampus is the sclerotic one (242 hemispheres) and on which side the sclerosis lies (121 patients; asymmetry features). Three feature sets were compared: FreeSurfer subfield volumes (Vol-FS), subfield means of the three surface features (Morph-SF) and vertex-wise surface features (Morph-Vx). Out-of-fold scores came from nested cross-validation with five outer folds grouped by patient and five inner folds for model selection between an *L*_2_-penalized logistic regression and a radial-basis support vector machine [35], with standardization and, for Morph-Vx, principal-component analysis (PCA) fitted inside the training folds; fold-wise decision values were converted to percentile ranks before pooling (Annex A.7). Performance was summarized by the area under the receiver operating characteristic (ROC) curve (AUC). The difference in AUC between surface and volumetric features was assessed on identical rows with the one-sided 95% lower bound from the DeLong test [36] and from 2,000 patient-level bootstrap resamples, using the smaller of the two. Non-inferiority margins of *−*0.05 (primary) and *−*0.10 (secondary) were fixed before analysis; a lower bound above zero was read as superiority.

### Robustness, sensitivity and exploratory analyses

The paired analysis was repeated on den-18k surfaces and compared with the primary maps after resampling in unfolded space (Pearson correlation of vertex maps; Lin’s concordance of the subfield means of the *d* maps [37]). As a sensitivity analysis, the side was re-derived from mean thickness, mean gyrification or FreeSurfer hippocampal volume alone, and the effects of each feature were recomputed with a side defined by a different feature; effects were also recomputed in the patients whose video-EEG lateralization was concordant with the study side (Annex A.8). Sub-field asymmetry *z*-scores were correlated (Spearman) with age, age at onset, disease duration and seizure frequency under Benjamini-Hochberg false-discovery-rate control [38], an analysis declared exploratory in advance.

### Software

All analyses were coded in Python 3.12.14 as custom scripts built on NumPy, SciPy, pandas, scikit-learn, joblib, nibabel, statsmodels and PyMC (with nutpie); figures were produced with Matplotlib and PyVista. Surface reconstruction used HippUnfold 2.0.0-dev and volumetry used FreeSurfer 8.2.0.

### Use of large language models

A large language model (Claude, Anthropic) was used to assist in writing and reviewing the analysis code, in reviewing the statistical modelling and in editing the English of the manuscript, as the authors are not native English speakers. The authors designed the study, checked the code and its outputs, verified every number and reference against the analysis outputs and the cited sources, and take full responsibility for the content of the manuscript.

## Data availability

Cam-CAN data are available from the Cam-CAN data repository (https://camcan-archive.mrc-cbu.cam.ac.uk/dataaccess/) upon application. Patient data from CEPESC are not publicly available because of the terms of the ethics approval and patient consent; derived, de-identified data may be shared by the corresponding author upon reasonable request and with the approval of the ethics committees.

## Code availability

The analysis code is archived at https://doi.org/10.5281/zenodo.24774220.

## Acknowledgements

The authors thank the patients and their families for their participation, and the clinical and technical staff of the Centro de Epilepsia de Santa Catarina involved in data acquisition and processing. R.D. thanks CAPES and CNPq for supporting his doctoral studies. Data collection and sharing for the normative sample were provided by the Cambridge Centre for Ageing and Neuroscience (Cam-CAN). Cam-CAN funding was provided by the UK Biotechnology and Biological Sciences Research Council (grant number BB/H008217/1), together with support from the UK Medical Research Council and the University of Cambridge, UK.

## Author contributions

R.D.: conceptualization, methodology, software, formal analysis, data curation, visualization, validation, writing (original draft, review and editing). C.R.C.: writing (review and editing). J.C.N.: investigation, methodology, validation, writing (review and editing). K.L.: investigation, validation, supervision, funding acquisition, writing (review and editing). R.W.: conceptualization, investigation, resources, data curation, supervision, project administration, funding acquisition, writing (review and editing). All authors reviewed and approved the final manuscript.

## Additional information

**Supplementary information** accompanies this paper (Annex A, auxiliary methodology; Annex B, Supplementary Figs. S1 to S9 and Supplementary Tables S1 to S7).

