## Supplementary Material for "One lesion, two geographies: thinning and loss of folding map different subfields in hippocampal sclerosis"

### Supplementary Information for
### *In hippocampal sclerosis, thinning and loss of folding peak in different subfields*

Rodrigo Debona[1,*], Cristiane Ribeiro de Carvalho[2], Jean Costa Nunes[3], Kátia Lin[4], Roger Walz[4]

[1]Instituto Nacional de Neurociência Translacional, Universidade Federal do Rio de Janeiro, Rio de Janeiro, RJ, Brazil
[2]Departamento de Ciências Fisiológicas, Universidade Federal de Santa Catarina, Florianópolis, SC, Brazil
[3]Neurodiagnostic Brazil, Florianópolis, SC, Brazil
[4]Departamento de Clínica Médica, Universidade Federal de Santa Catarina, Florianópolis, SC, Brazil

[*]Corresponding author: r.debona@ufrj.br (ORCID 0000-0002-7316-5450)

**Annex B. Supplementary figures and tables** **7**

### Annex A. Auxiliary methodology

This annex gives the procedural detail behind the Methods of the main text; the analysis code is archived at `https://doi.org/10.5281/zenodo.22922904`. Section numbers correspond to the cross-references in the main text (A.1 to A.8). Supplementary tables referenced in the Results are listed in A.9.

#### A.1 Surface reconstruction and quality control

HippUnfold 2.0.0-dev (DeKraker et al., 2022) processes each T1-weighted image as follows. The image is cropped around each hippocampus and resampled to an oblique coronal frame aligned with the hippocampal long axis. A convolutional network (nnU-Net) segments the hippocampal grey matter, the stratum radiatum/lacunosum/moleculare and the dentate gyrus. Laplace's equation is solved within the grey matter along the anterior-posterior, proximal-distal and inner-outer axes; the two tangential solutions define the unfolded coordinate system and the radial solution defines the laminar depth. Inner, midthickness and outer surfaces are generated as triangle meshes whose vertices lie on a regular grid in unfolded space, so that vertex indices denote the same intrinsic location in every hippocampus. Two densities were used: den-8k (8,192 vertices, 128 along the anterior-posterior and 64 along the proximal-distal axis) and den-18k.

Three native metrics were taken from the midthickness surface. Thickness is the length of the inner-outer Laplace streamline through the vertex, in mm. Gyrification is the local ratio between the area of the folded (native-space) midthickness surface and the area of the same neighbourhood on the unfolded sheet; it is unitless, equals 1 for an unfolded sheet and rises where the sheet is more folded, most strongly at the digitations of the anterior hippocampus. Curvature is the signed mean curvature of the midthickness surface, in $\text{mm}^{-1}$. Subfield labels were taken from the multihist7 atlas projected onto the same surface; at den-8k the subiculum comprises 2,417 vertices, CA1 3,666, CA2 608, CA3 748 and CA4 749. The atlas labels were identical across all subjects at the same density, as expected from the unfolded correspondence, and this was verified.

Quality control screened every hemisphere for (i) mean thickness or folded surface area beyond three standard deviations of the pooled distribution, (ii) any missing vertex value, and (iii) a Dice coefficient below 0.70 between the nnU-Net segmentation and the template-registered segmentation, which HippUnfold reports as a quality metric. Flagged hemispheres were inspected visually. Three patients in whom at least one hemisphere had a Dice coefficient below 0.60 or an implausibly small surface area (sub-011, sub-022, sub-070 in the study coding) were excluded from all analyses before any statistical test was run, and both hemispheres of each excluded patient were removed. One Cam-CAN hemisphere had a Dice coefficient below 0.60 and was retained after inspection showed an intact surface. Mean Dice in the retained data was 0.77 to 0.79 per cohort and hemisphere.

#### A.2 Normative sample

From the 652 Cam-CAN participants (Shafto et al., 2014; Taylor et al., 2017) with complete den-8k output, 124 were sampled to match the age and sex distribution of the patients with known demographics ($n = 64$). Patients were binned into age bands (18–24, 25–29, 30–34, 35–39, 40–44, 45–49, 50–54, 55–65 years) crossed with sex, and quotas proportional to the patients' cell frequencies (rounded by largest remainder to a total of 124) were drawn at random without replacement within each cell of the Cam-CAN pool restricted to 18–65 years. Fifty seeded draws were generated and the draw with the smallest sum of the standardized mean difference in age and the absolute difference in the proportion of women was kept (final standardized mean difference in age $< 0.01$; 52.4% versus 53.1% women). A reserve of 30 further participants was drawn to replace any failure, but none was needed. Coverage matching was preferred to one-to-one pairing because the normative sample is used to estimate a distribution (mean and standard deviation of asymmetry at every vertex), not to form matched pairs.

#### A.3 FreeSurfer subfield volumetry

Patient T1-weighted images were processed with FreeSurfer 8.2.0 `recon-all` (Fischl, 2012) followed by the hippocampal subfield module, which fits an ex vivo ultra-high-resolution probabilistic atlas to the T1-weighted image (Iglesias et al., 2015). The module's fine-grained labels were aggregated into ten regions per hemisphere as follows: whole hippocampus; subiculum (subiculum, presubiculum and parasubiculum, body and head portions combined); CA1; CA3 (which in this atlas includes CA2); CA4; dentate gyrus (GC-ML-DG); molecular layer (molecular_layer_HP); hippocampal tail; hippocampus-amygdala transition area (HATA); and fimbria. The hippocampal fissure and the whole-body and whole-head aggregates were discarded. Volumes were divided by the estimated total intracranial volume from `recon-all` and multiplied by $10^3$ for numerical convenience. These ten normalized volumes per hemisphere form the Vol-FS feature set of the lateralization benchmark.

#### A.4 Vertex-wise inference and spatial nulls

**TFCE and permutation.** Threshold-free cluster enhancement (Smith and Nichols, 2009) was computed on the vertex adjacency of the unfolded triangle mesh as $\mathrm{TFCE}(v) = \sum_h e(v,h)^E \, h^H \, \Delta h$, with $E = 0.5$, $H = 2$, 100 steps between zero and the maximum of the statistic, and $e(v,h)$ the number of vertices in the connected component containing $v$ at threshold $h$; positive and negative statistics were enhanced separately. The null distribution of the maximum absolute TFCE value was built from 5,000 permutations, sign flips of each patient's difference map for the paired design and shuffles of group labels for the two-sample design (Winkler et al., 2014); the family-wise corrected $P$ value of a vertex is $(1 + \#\{\text{null} \geq \text{observed}\})/(1 + 5{,}000)$.

**Effect sizes.** The paired Cohen's $d$ at a vertex is the mean of the ipsilateral minus contralateral differences divided by their standard deviation. Its 95% BCa interval (Efron, 1987) used 10,000 bootstrap resamples of patients; the bias correction was taken from the fraction of resamples below the observed $d$ and the acceleration from the skewness of the jackknife distribution of $d$, computed exactly by leave-one-out.

**Surrogates on the unfolded grid.** Because the den-8k template is a regular $128 \times 64$ grid in unfolded coordinates, a vertex map can be written as a $128 \times 64$ image. Each surrogate of the thickness $d$ map was generated by a cyclic translation of this image by a random offset along both axes (between 10% and 90% of the axis length) followed by a random reflection of each axis, treating the sheet as a torus. This preserves the value distribution and the spatial autocorrelation of the map exactly, up to the wrap-around seam, and is the unfolded-space counterpart of the spin test (Alexander-Bloch et al., 2018) and of variogram-matched surrogates (Burt et al., 2020). The same operation applied to the binary significance mask of thickness gave the null for the overlap with the gyrification mask. One thousand surrogates were used; $P$ values are one-sided for the overlap (the dissociation hypothesis predicts less overlap than chance) and two-sided for the correlation.

#### A.5 Hierarchical Bayesian model of subfield effects

For each feature, let $\Delta_{sk}$ be the ipsilateral minus contralateral subfield mean of patient $s$ in subfield $k$ ($K = 5$). The model is

$$\Delta_{sk} \sim \mathcal{N}(\mu_k, \sigma_k), \qquad \sigma_k \sim \text{Half-Normal}(2s),$$

$$\mu_k \sim \mathcal{N}(\mu_0, \tau), \qquad \mu_0 \sim \mathcal{N}(0, s), \qquad \tau \sim \text{Half-Cauchy}(s),$$

where $s$ is the pooled standard deviation of $\Delta$ across patients and subfields, so that all priors are weakly informative on the scale of the data. The subfield means are partially pooled through $\mu_0$ and $\tau$; the standardized effect of interest is $d_k = \mu_k/\sigma_k$. Posteriors were sampled with the No-U-Turn sampler (Hoffman and Gelman, 2014) as implemented in PyMC (Salvatier et al., 2016) with the nutpie backend: four chains, 2,000 warm-up iterations and 6,000 retained draws per chain, target acceptance 0.95. Convergence was assessed with the rank-normalized split $\hat{R}$ and the bulk effective sample size (Vehtari et al., 2021) and by the number of divergent transitions; all three features gave $\hat{R} = 1.00$, bulk effective sample sizes above 16,000 and no divergences.

From the posterior draws we report, per subfield, the median and the 94% highest-density interval of $d_k$, $P(d_k < 0)$, and $P(|d_k| > r)$ for $r \in \{0.2, 0.5, 0.8\}$, the conventional small, medium and large thresholds used as a region-of-practical-equivalence grid (Kruschke, 2018). The probability of an a priori ordering $o_1 \succ o_2 \succ \cdots \succ o_5$ (from largest to smallest loss) is the fraction of draws in which $d_{o_1} < d_{o_2} < \cdots < d_{o_5}$; because this requires all four consecutive inequalities to hold, it is a strict criterion, and it is complemented by the Spearman correlation between the specified ranks and the posterior ranks in each draw and by the full matrix of pairwise probabilities $P(d_i < d_j)$. For curvature no ordering was specified beyond the a priori expectation, later refuted, that CA4 would show the largest increase.

#### A.6 Normative asymmetry: definitions and covariate adjustment

The asymmetry index of a positive-valued feature $x$ is $\text{AI} = 2(x_a - x_b)/(x_a + x_b)$, the difference relative to the mean of the two hemispheres; it lies in $(-2, 2)$ and is invariant to multiplication of both hemispheres by the same constant. In patients $a$ is the ipsilateral and $b$ the contralateral hippocampus; in the normative sample the index is oriented to the side of sclerosis being analysed, left minus right when the patients have left HS and right minus left when they have right HS, so that a patient and a healthy participant are compared on the same anatomical contrast. Because the two features on which the index is defined are strictly positive, no vertex required special handling; the signed curvature has no meaningful ratio and was excluded from this tier.

The two-sample comparison used Welch's $t$ statistic per vertex with TFCE and 5,000 label-shuffling permutations. Normative $z$ maps were defined as $(\text{AI}_{\text{patient}} - \bar{\text{AI}}_{\text{norm}})/\text{SD}_{\text{norm}}$ with the mean and standard deviation taken over the 124 oriented normative maps. Per patient, we recorded the mean $z$ over all vertices, the percentage of vertices below $-2$ and the subfield means of $z$. For the age- and sex-adjusted reference, a linear model $\text{AI} \sim 1 + \text{age} + \text{sex}$ was fitted at every vertex in the normative sample; patients with known age and sex ($n = 64$) were standardized on the residual standard deviation of that model after subtracting their predicted value, and the resulting maps were compared with the unadjusted ones by the vertex-wise correlation and the mean shift per patient.

#### A.7 Lateralization benchmark

**Tasks and rows.** In the hemisphere-level task each patient contributes two rows (left and right hippocampus) labelled by whether that hippocampus is the sclerotic one (242 rows, exactly balanced). In the subject-level task each patient contributes one row of left-right asymmetry features labelled by side of sclerosis (121 rows; right HS positive). Curvature, being signed, entered the subject-level task as a plain left-right difference rather than as a ratio.

**Feature sets.** Vol-FS: the ten normalized FreeSurfer volumes (A.3). Morph-SF: the five subfield means of thickness, gyrification and curvature (15 features). Morph-Vx: the three vertex-wise maps concatenated (24,576 features).

**Cross-validation.** Outer folds were five stratified group folds (shuffled, fixed seed) with the patient as group, so that the two hemispheres of a patient never straddled a fold. Within each outer training fold a five-fold grouped grid search selected, by inner area under the ROC curve, between an $L_2$-regularized logistic regression with $C \in \{0.01, 0.1, 1, 10\}$ and a radial-basis support vector machine with $C \in \{0.1, 1, 10\}$ and $\gamma \in \{\text{scale}, 0.01, 0.001\}$, both with balanced class weights (Pedregosa et al., 2011). Standardization and, for Morph-Vx, a principal-component reduction retaining 90% of the variance were steps of the pipeline and were therefore fitted on the training portion of every split. The winning pipeline was refitted on the outer training fold and its decision function on the outer test fold was converted to percentile ranks within that fold before pooling. This step has two purposes: the pooled area under the curve then equals the average of the fold-wise areas, and the scores of different model families chosen in different folds become comparable. The chosen family and hyperparameters per fold are listed in Supplementary Table S3.

**Non-inferiority.** On the pooled out-of-fold scores, $\Delta\text{AUC}$ between a surface feature set and Vol-FS was tested with the DeLong method for correlated ROC curves (DeLong et al., 1988), giving a one-sided 95% lower bound $\Delta\text{AUC} - 1.645\,\text{SE}$, and with 2,000 bootstrap resamples of patients (both hemispheres of a resampled patient move together), giving the 5th percentile of $\Delta\text{AUC}$. The smaller of the two bounds was used. Non-inferiority at the primary margin requires the bound to exceed $-0.05$, at the secondary margin $-0.10$; superiority requires it to exceed 0. Both margins were fixed before analysis.

#### A.8 Reliability and sensitivity procedures

**Surface density.** The paired analysis was repeated on den-18k surfaces. Each den-8k vertex was mapped to its nearest den-18k vertex in unfolded coordinates, the den-18k $d$ map was read at those positions, and the two maps were compared by Pearson correlation; subfield $d$ values were compared by Lin's concordance correlation coefficient (Lin, 1989).

**Cross-lateralization.** Three data-driven side definitions were derived per patient: the hemisphere with the smaller mean thickness, with the smaller mean gyrification, and with the smaller FreeSurfer whole-hippocampus volume. Agreement with the study side was recorded. The subfield effects of thickness were recomputed with the side defined by gyrification, those of gyrification and curvature with the side defined by thickness, and those of all features with the side defined by volume, so that no feature was evaluated with a side derived from itself.

**Video-EEG concordance.** Video-EEG ictal-onset lateralization was available for 18 patients and concordant with the study side in 15; interictal lateralization was available for 16 and concordant in 14. Subfield effects were recomputed in the 15 concordant patients.

**Exploratory clinical correlations.** Spearman correlations between the subfield means of the individual $z$ maps (thickness and gyrification, five subfields each) and age, age at onset, disease duration and monthly frequency of focal impaired-awareness seizures were computed in the patients with each variable (40 tests) with Benjamini-Hochberg control of the false discovery rate (Benjamini and Hochberg, 1995).

#### A.9 Supplementary tables

Annex B collects the supplementary figures (S1 to S9) and tables. Table S1: vertex-wise paired summary per feature and subfield. Table S2: paired effects computed separately within left and right HS. Table S3: model family, hyperparameters and inner-fold AUC per outer fold of the lateralization benchmark. Table S4: subfield effects under alternative side definitions. Table S5: subfield effects in the video-EEG-concordant subset. Table S6: reliability across surface densities. Table S7: exploratory clinical correlations.

### Annex B. Supplementary figures and tables

#### B.1 Supplementary figures

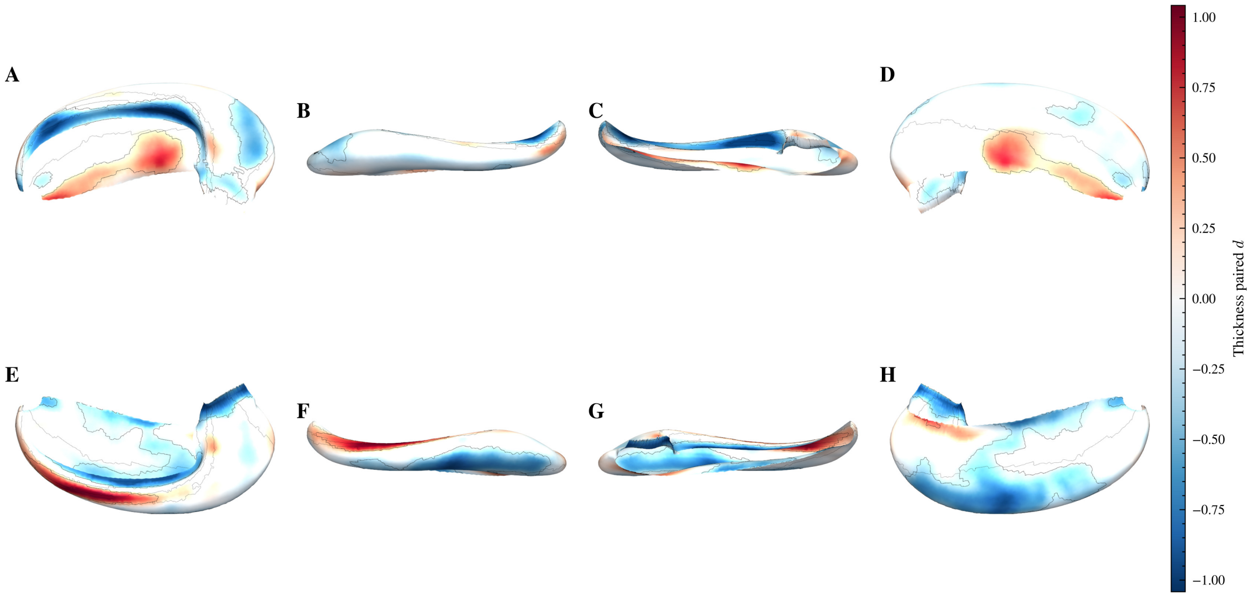

**Figure S1:** Thickness: paired ipsilateral minus contralateral effect by side of sclerosis on the folded hippocampus. Top row, left MTLE-HS ($n = 73$) on the group-average left hippocampus; bottom row, right MTLE-HS ($n = 48$) on its mirror image; columns, dorsal (A, E), lateral (B, F), medial (C, G) and ventral (D, H) views. Map, paired Cohen's $d$ computed within each side; black contour, within-side TFCE sign-flip FWER $< 0.05$; thin lines, subfield borders; one colour scale for all panels. The pooled analysis of the main text is the primary inference (Table S2).

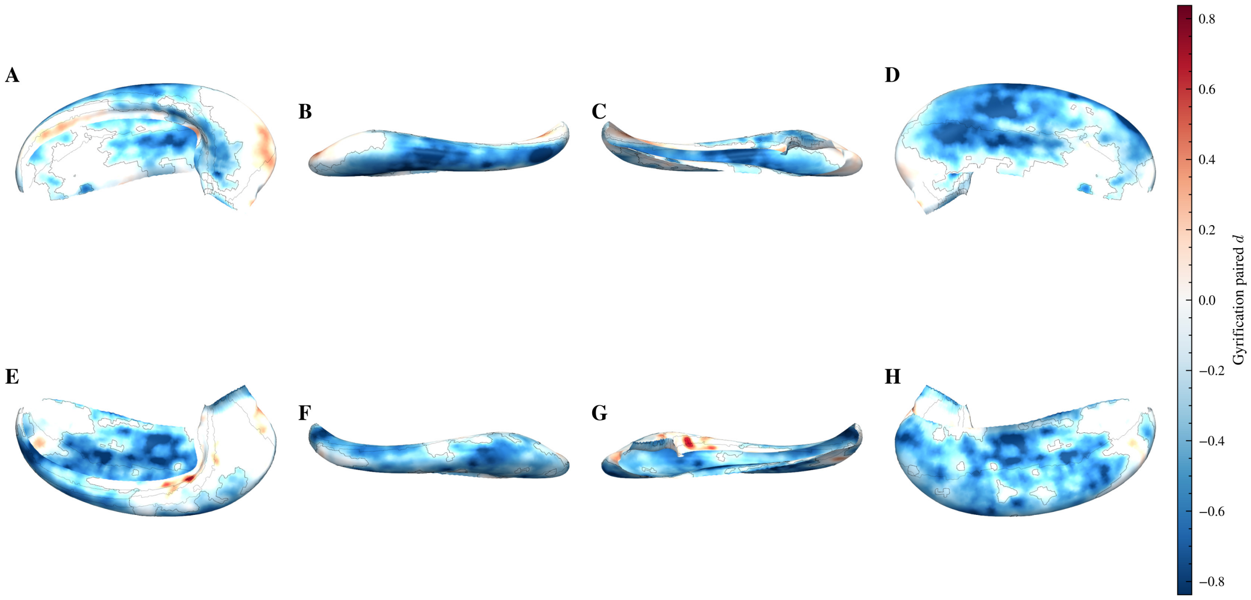

**Figure S2:** Gyrification: paired ipsilateral minus contralateral effect by side of sclerosis, same layout as Fig. S1.

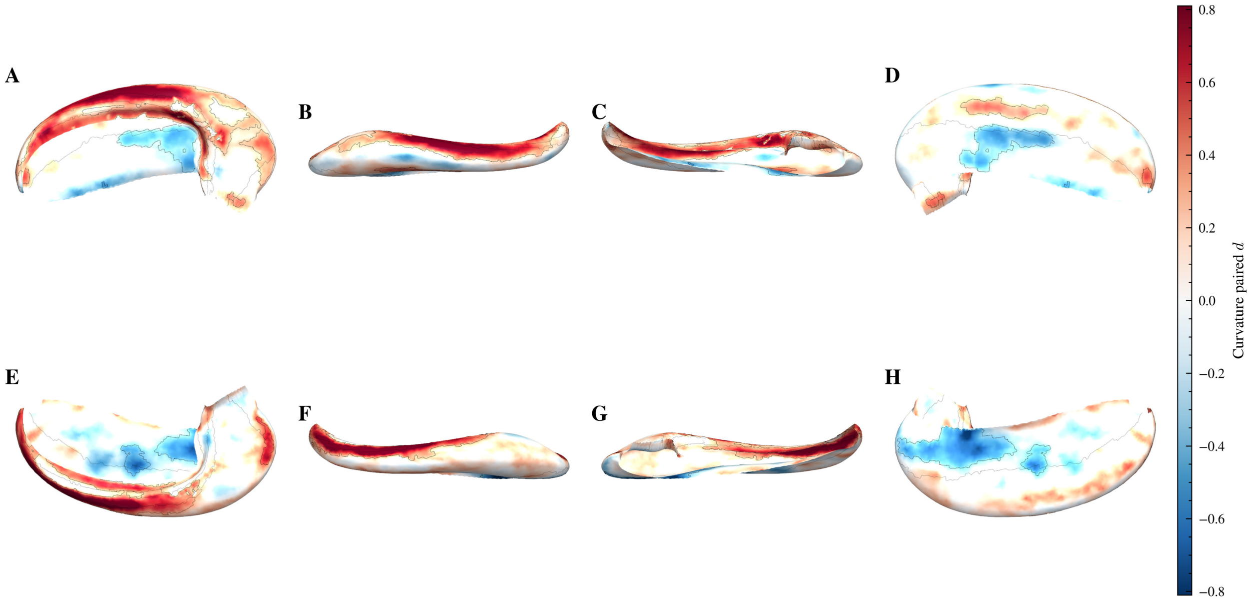

**Figure S3:** Curvature: paired ipsilateral minus contralateral effect by side of sclerosis, same layout as Fig. S1. Positive values (red) denote an ipsilateral increase in mean curvature.

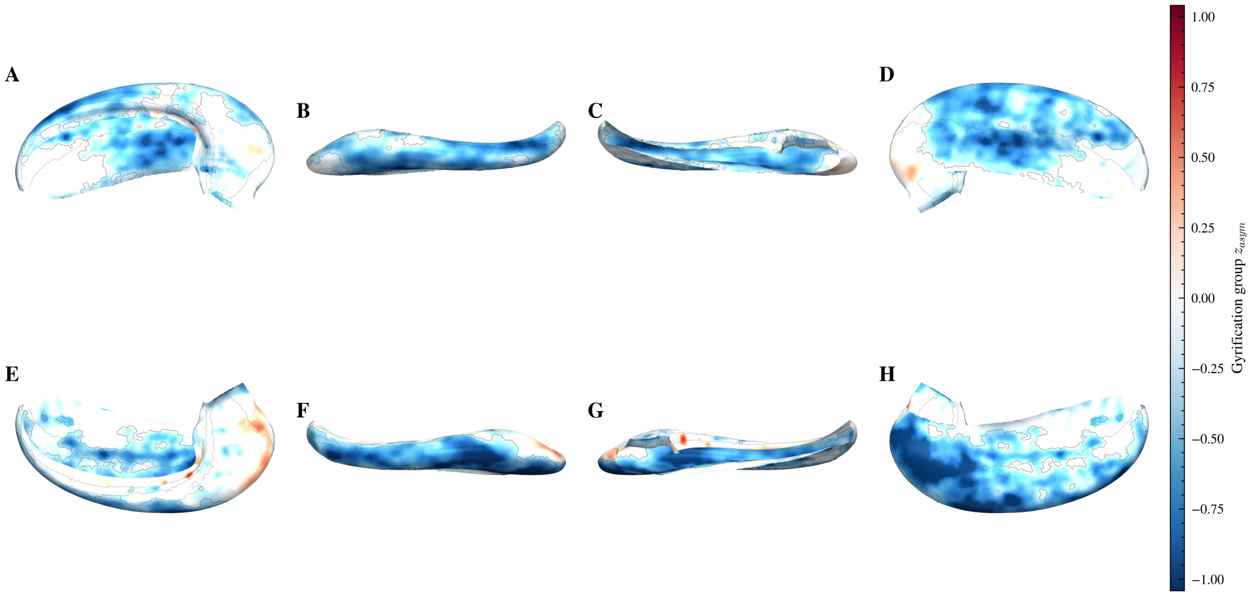

**Figure S4:** Gyrification asymmetry against the normative reference by side of sclerosis. Group mean normative asymmetry $z$ of gyrification for left MTLE-HS ($n = 73$; A to D; ipsilateral versus contralateral asymmetry index against the left-minus-right index of the 124 Cam-CAN participants) and right MTLE-HS ($n = 48$; E to H; against the right-minus-left index), rendered on the group-average hippocampus of the corresponding side in dorsal, lateral, medial and ventral views; black contour, two-sample TFCE FWER $< 0.05$; thin lines, subfield borders; one colour scale for all panels. This is the gyrification counterpart of Fig. 4 in the main text.

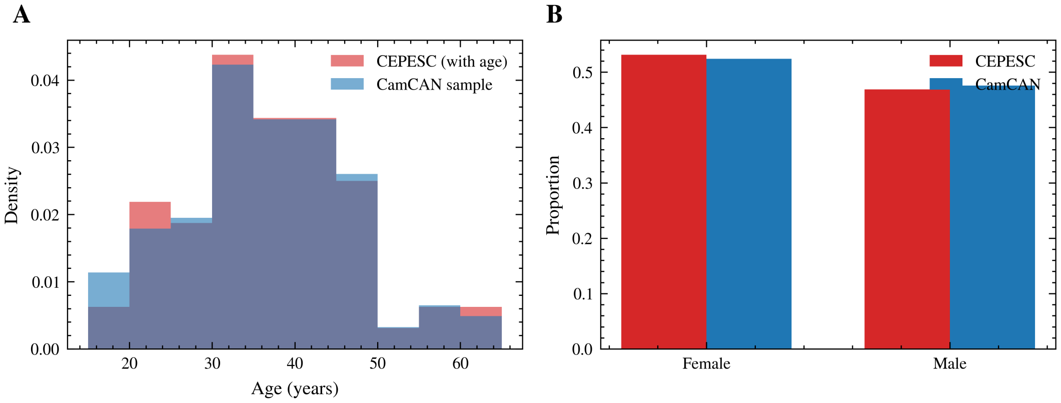

**Figure S5:** Demographic matching of the normative sample. (A) Age distributions of the patients with known age ($n = 64$) and of the coverage-matched Cam-CAN sample ($n = 124$). (B) Proportion of women and men in the two groups.

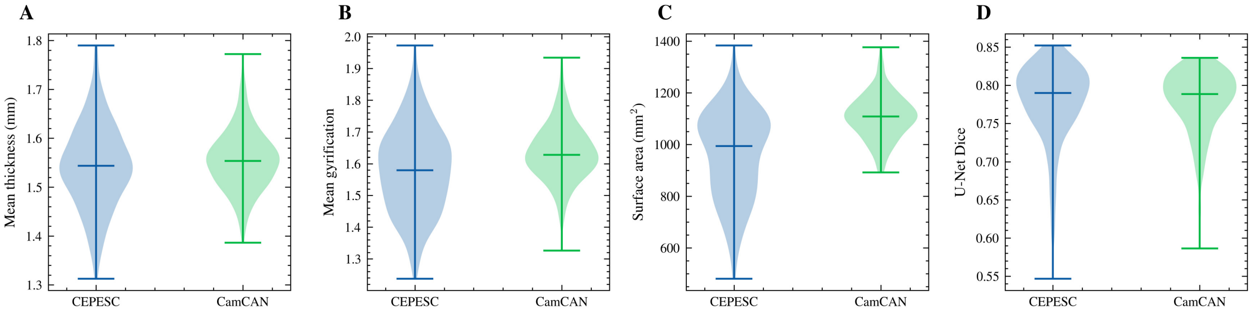

**Figure S6:** Hemisphere-level quality control in both cohorts, after exclusion of the three patients described in Annex A.1. (A) Mean hippocampal thickness per hemisphere. (B) Mean gyrification. (C) Folded midthickness surface area. (D) HippUnfold U-Net Dice coefficient. Offsets between cohorts reflect the difference in field strength and are not interpreted; only within-subject asymmetry is compared across cohorts.

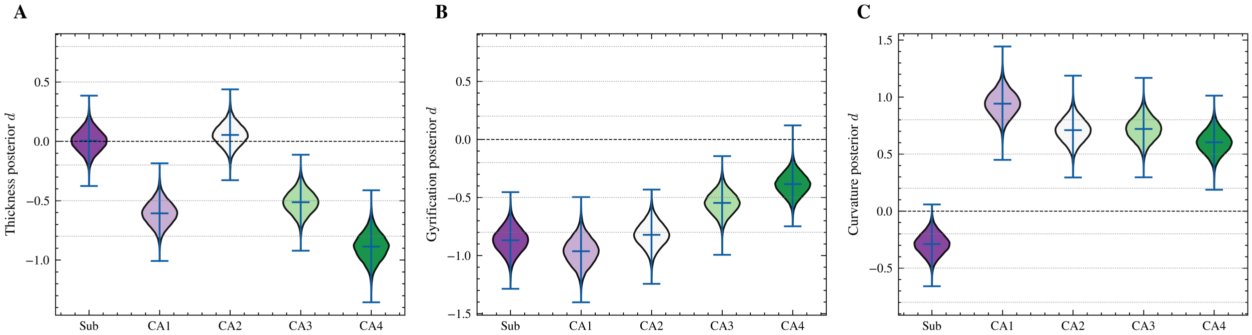

**Figure S7:** Posterior distributions of the paired $d$ per subfield from the hierarchical model (Annex A.5) for (A) thickness, (B) gyrification and (C) curvature. Dashed line, zero; dotted lines, the region-of-practical-equivalence grid at $\pm 0.2$, $\pm 0.5$ and $\pm 0.8$.

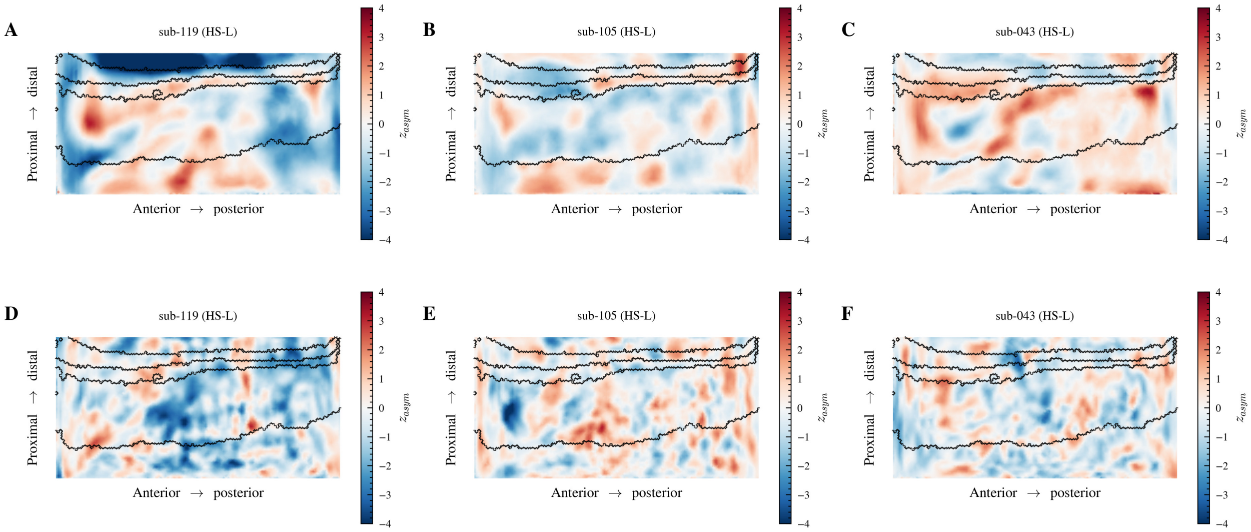

**Figure S8:** Individual normative asymmetry maps for three exemplar patients on the unfolded template, chosen at the 10th (A, D), 50th (B, E) and 90th (C, F) percentile of the mean thickness $z$ across patients; top row thickness, bottom row gyrification; colour scale $\pm 4$ SD of the normative asymmetry.

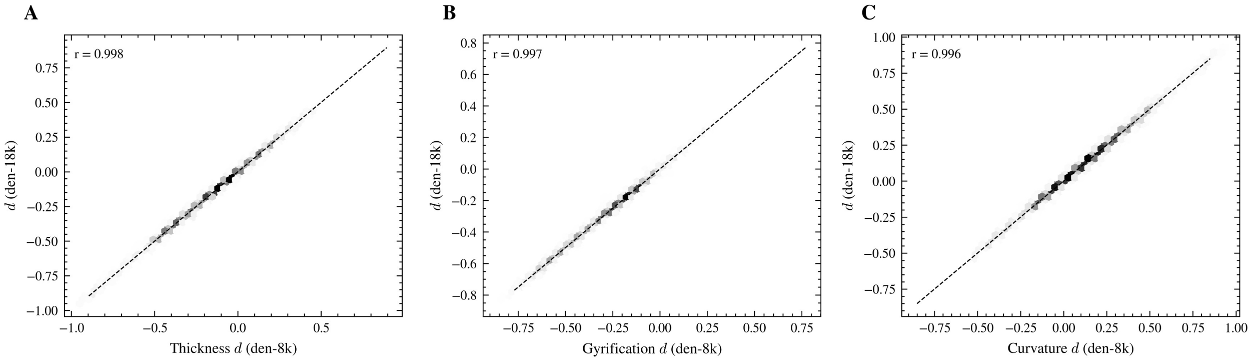

**Figure S9:** Reliability across surface densities: vertex-wise paired $d$ at den-8k against den-18k (resampled to the den-8k template in unfolded space) for (A) thickness, (B) gyrification and (C) curvature; dashed line, identity (Table S6).

#### B.2 Supplementary tables

**Table S1:** Vertex-wise paired analysis (ipsilateral minus contralateral, N = 121) per feature and subfield: number of vertices, percentage significant after TFCE sign-flip FWER correction (per feature, and Bonferroni across the three features), percentage significant as a decrease or an increase, mean paired Cohen's $d$ and peak absolute $t$.

| Feature | Subfield | Vertices | Sig. (%) | Sig. Bonf. (%) | Decrease (%) | Increase (%) | Mean d | Peak —t— |
|---|---|---|---|---|---|---|---|---|
| Thickness | Sub | 2417 | 8.7 | 5.6 | 8.7 | 0.0 | 0.0 | 5.5 |
| Thickness | CA1 | 3666 | 48.4 | 46.2 | 48.2 | 0.2 | -0.2 | 5.9 |
| Thickness | CA2 | 608 | 26.2 | 20.1 | 14.6 | 11.5 | 0.04 | 5.7 |
| Thickness | CA3 | 748 | 63.1 | 60.6 | 63.1 | 0.0 | -0.28 | 9.2 |
| Thickness | CA4 | 749 | 93.6 | 92.0 | 93.6 | 0.0 | -0.59 | 10.5 |
| Gyrification | Sub | 2417 | 65.3 | 57.3 | 65.3 | 0.0 | -0.29 | 9.4 |
| Gyrification | CA1 | 3666 | 76.8 | 73.9 | 76.8 | 0.0 | -0.34 | 9.0 |
| Gyrification | CA2 | 608 | 89.3 | 86.5 | 89.3 | 0.0 | -0.28 | 7.0 |
| Gyrification | CA3 | 748 | 59.8 | 51.9 | 59.8 | 0.0 | -0.19 | 4.7 |
| Gyrification | CA4 | 749 | 17.1 | 8.3 | 17.1 | 0.0 | -0.08 | 5.5 |
| Curvature | Sub | 2417 | 24.4 | 22.2 | 21.2 | 3.2 | -0.09 | 6.7 |
| Curvature | CA1 | 3666 | 34.7 | 29.7 | 1.7 | 33.1 | 0.16 | 10.1 |
| Curvature | CA2 | 608 | 70.2 | 63.7 | 0.0 | 70.2 | 0.34 | 10.2 |
| Curvature | CA3 | 748 | 79.9 | 74.7 | 0.0 | 79.9 | 0.3 | 6.9 |
| Curvature | CA4 | 749 | 70.5 | 69.3 | 0.0 | 70.5 | 0.29 | 7.0 |

**Table S2:** Paired ipsilateral minus contralateral effects computed separately within left ($n = 73$) and right ($n = 48$) HS: mean paired $d$ per subfield and percentage of subfield vertices significant after within-side TFCE sign-flip FWER correction. The pooled analysis of the main text is the primary inference.

| Feature | Subfield | d HS-left | Sig. HS-left (%) | d HS-right | Sig. HS-right (%) |
|---|---|---|---|---|---|
| Thickness | Sub | 0.11 | 26.6 | -0.17 | 23.5 |
| Thickness | CA1 | -0.17 | 18.0 | -0.25 | 34.0 |
| Thickness | CA2 | -0.12 | 33.2 | 0.28 | 28.8 |
| Thickness | CA3 | -0.53 | 77.7 | 0.0 | 30.9 |
| Thickness | CA4 | -0.64 | 87.3 | -0.57 | 69.0 |
| Gyrification | Sub | -0.24 | 42.5 | -0.37 | 58.5 |
| Gyrification | CA1 | -0.38 | 68.5 | -0.31 | 54.4 |
| Gyrification | CA2 | -0.36 | 77.5 | -0.15 | 23.2 |
| Gyrification | CA3 | -0.24 | 58.2 | -0.13 | 31.6 |
| Gyrification | CA4 | -0.07 | 23.9 | -0.1 | 26.8 |
| Curvature | Sub | -0.05 | 13.7 | -0.16 | 19.7 |
| Curvature | CA1 | 0.18 | 28.0 | 0.12 | 8.1 |
| Curvature | CA2 | 0.32 | 53.3 | 0.39 | 50.2 |
| Curvature | CA3 | 0.4 | 76.9 | 0.2 | 24.2 |
| Curvature | CA4 | 0.33 | 65.8 | 0.25 | 35.1 |

**Table S3:** Lateralization benchmark: model family and hyperparameters selected in each outer fold by the inner grouped grid search, with the inner-fold AUC. Vol-FS, FreeSurfer subfield volumes; Morph-SF, subfield means of the surface features; Morph-Vx, vertex-wise surface features with PCA.

| Task | Features | Fold | Model | Hyperparameters | Inner AUC | n train | n test |
|---|---|---|---|---|---|---|---|
| Hemisphere | Vol-FS | 1 | SVC (RBF) | C: 10.0, gamma: 0.001 | 0.806 | 194 | 48 |
| Hemisphere | Vol-FS | 2 | Logistic (L2) | C: 0.1 | 0.817 | 194 | 48 |
| Hemisphere | Vol-FS | 3 | SVC (RBF) | C: 10.0, gamma: 0.001 | 0.794 | 194 | 48 |
| Hemisphere | Vol-FS | 4 | Logistic (L2) | C: 0.1 | 0.798 | 192 | 50 |
| Hemisphere | Vol-FS | 5 | Logistic (L2) | C: 0.01 | 0.788 | 194 | 48 |
| Hemisphere | Morph-SF | 1 | SVC (RBF) | C: 1.0, gamma: 0.01 | 0.864 | 194 | 48 |
| Hemisphere | Morph-SF | 2 | SVC (RBF) | C: 1.0, gamma: 0.01 | 0.842 | 194 | 48 |
| Hemisphere | Morph-SF | 3 | Logistic (L2) | C: 0.1 | 0.852 | 194 | 48 |
| Hemisphere | Morph-SF | 4 | SVC (RBF) | C: 1.0, gamma: 0.01 | 0.829 | 192 | 50 |
| Hemisphere | Morph-SF | 5 | SVC (RBF) | C: 0.1, gamma: 0.01 | 0.824 | 194 | 48 |
| Hemisphere | Morph-Vx | 1 | SVC (RBF) | C: 10.0, gamma: scale | 0.869 | 194 | 48 |
| Hemisphere | Morph-Vx | 2 | SVC (RBF) | C: 10.0, gamma: scale | 0.844 | 194 | 48 |
| Hemisphere | Morph-Vx | 3 | SVC (RBF) | C: 10.0, gamma: scale | 0.837 | 194 | 48 |
| Hemisphere | Morph-Vx | 4 | SVC (RBF) | C: 0.1, gamma: scale | 0.818 | 192 | 50 |
| Hemisphere | Morph-Vx | 5 | SVC (RBF) | C: 0.1, gamma: scale | 0.821 | 194 | 48 |
| Subject | Vol-FS | 1 | SVC (RBF) | C: 1.0, gamma: 0.01 | 0.989 | 96 | 25 |
| Subject | Vol-FS | 2 | Logistic (L2) | C: 0.01 | 0.979 | 97 | 24 |
| Subject | Vol-FS | 3 | SVC (RBF) | C: 10.0, gamma: 0.001 | 0.953 | 97 | 24 |
| Subject | Vol-FS | 4 | Logistic (L2) | C: 0.01 | 0.963 | 97 | 24 |
| Subject | Vol-FS | 5 | Logistic (L2) | C: 0.1 | 0.953 | 97 | 24 |
| Subject | Morph-SF | 1 | SVC (RBF) | C: 0.1, gamma: 0.001 | 0.951 | 96 | 25 |
| Subject | Morph-SF | 2 | SVC (RBF) | C: 1.0, gamma: 0.01 | 0.962 | 97 | 24 |
| Subject | Morph-SF | 3 | Logistic (L2) | C: 0.01 | 0.958 | 97 | 24 |
| Subject | Morph-SF | 4 | SVC (RBF) | C: 0.1, gamma: 0.001 | 0.967 | 97 | 24 |
| Subject | Morph-SF | 5 | SVC (RBF) | C: 0.1, gamma: 0.001 | 0.933 | 97 | 24 |
| Subject | Morph-Vx | 1 | SVC (RBF) | C: 0.1, gamma: scale | 0.942 | 96 | 25 |
| Subject | Morph-Vx | 2 | SVC (RBF) | C: 1.0, gamma: scale | 0.935 | 97 | 24 |
| Subject | Morph-Vx | 3 | SVC (RBF) | C: 0.1, gamma: scale | 0.914 | 97 | 24 |
| Subject | Morph-Vx | 4 | SVC (RBF) | C: 0.1, gamma: scale | 0.949 | 97 | 24 |
| Subject | Morph-Vx | 5 | SVC (RBF) | C: 10.0, gamma: scale | 0.9 | 97 | 24 |

**Table S4:** Cross-lateralization sensitivity: subfield paired $d$ with the study (radiological) side, with the side re-derived from a different surface feature alone (the hemisphere with the smaller mean value), and with the side re-derived from FreeSurfer whole-hippocampus volume. Agreement of the data-derived sides with the study side: thickness 76.9%, gyrification 82.6%, FreeSurfer volume 91.7%.

| Feature | Subfield | d, study side | d, side from other feature | Other feature | d, side from FS volume |
|---|---|---|---|---|---|
| Thickness | Sub | 0.01 | -0.06 | Gyrification | -0.14 |
| Thickness | CA1 | -0.61 | -0.59 | Gyrification | -0.68 |
| Thickness | CA2 | 0.06 | 0.12 | Gyrification | 0.1 |
| Thickness | CA3 | -0.52 | -0.39 | Gyrification | -0.43 |
| Thickness | CA4 | -0.92 | -0.72 | Gyrification | -0.76 |
| Gyrification | Sub | -0.88 | -0.51 | Thickness | -0.79 |
| Gyrification | CA1 | -1.01 | -0.51 | Thickness | -1.01 |
| Gyrification | CA2 | -0.83 | -0.42 | Thickness | -0.79 |
| Gyrification | CA3 | -0.54 | -0.28 | Thickness | -0.48 |
| Gyrification | CA4 | -0.37 | -0.19 | Thickness | -0.32 |
| Curvature | Sub | -0.3 | -0.29 | Thickness | -0.31 |
| Curvature | CA1 | 0.95 | 0.63 | Thickness | 0.94 |
| Curvature | CA2 | 0.72 | 0.38 | Thickness | 0.67 |
| Curvature | CA3 | 0.74 | 0.51 | Thickness | 0.76 |
| Curvature | CA4 | 0.62 | 0.47 | Thickness | 0.5 |

**Table S5:** Subfield paired $d$ in the full cohort and in the $n = 15$ patients whose video-EEG ictal-onset lateralization was available and concordant with the study side.

| Feature | Subfield | d, all patients | d, VEEG-concordant |
| --- | --- | --- | --- |
| Thickness | Sub | 0.01 | 0.05 |
| Thickness | CA1 | -0.61 | -1.24 |
| Thickness | CA2 | 0.06 | 0.13 |
| Thickness | CA3 | -0.52 | -0.26 |
| Thickness | CA4 | -0.92 | -0.82 |
| Gyrification | Sub | -0.88 | -1.09 |
| Gyrification | CA1 | -1.01 | -1.13 |
| Gyrification | CA2 | -0.83 | -1.06 |
| Gyrification | CA3 | -0.54 | -1.03 |
| Gyrification | CA4 | -0.37 | -1.23 |
| Curvature | Sub | -0.3 | -0.23 |
| Curvature | CA1 | 0.95 | 1.37 |
| Curvature | CA2 | 0.72 | 0.57 |
| Curvature | CA3 | 0.74 | 0.5 |
| Curvature | CA4 | 0.62 | 0.72 |

**Table S6:** Reliability of the paired effect maps across surface densities: den-18k maps resampled to the den-8k template in unfolded space and compared by Pearson correlation of the vertex-wise $d$ maps and by Lin's concordance of the subfield-level $d$.

| Feature | r, vertex maps | Lin CCC, subfield d | Mean —diff— subfield d |
| --- | --- | --- | --- |
| Thickness | 0.998 | 1.0 | 0.003 |
| Gyrification | 0.997 | 1.0 | 0.002 |
| Curvature | 0.996 | 1.0 | 0.003 |

**Table S7:** Exploratory Spearman correlations between the subfield means of the individual normative asymmetry $z$-maps and clinical variables, with Benjamini-Hochberg false-discovery-rate control across the 40 tests. None survived correction.

| Feature | Subfield | Clinical variable | n | Spearman rho | P (raw) | P (FDR) |
|---|---|---|---|---|---|---|
| Gyrification | CA1 | Age (y) | 64 | 0.23 | 0.064 | 0.965 |
| Gyrification | CA1 | Age at onset (y) | 39 | 0.36 | 0.025 | 0.965 |
| Gyrification | CA1 | Disease duration (y) | 45 | 0.01 | 0.961 | 0.979 |
| Gyrification | CA1 | FIAS per month | 62 | 0.07 | 0.609 | 0.965 |
| Gyrification | CA2 | Age (y) | 64 | 0.16 | 0.208 | 0.965 |
| Gyrification | CA2 | Age at onset (y) | 39 | 0.22 | 0.168 | 0.965 |
| Gyrification | CA2 | Disease duration (y) | 45 | -0.07 | 0.666 | 0.965 |
| Gyrification | CA2 | FIAS per month | 62 | 0.03 | 0.844 | 0.977 |
| Gyrification | CA3 | Age (y) | 64 | 0.16 | 0.211 | 0.965 |
| Gyrification | CA3 | Age at onset (y) | 39 | 0.2 | 0.232 | 0.965 |
| Gyrification | CA3 | Disease duration (y) | 45 | -0.0 | 0.979 | 0.979 |
| Gyrification | CA3 | FIAS per month | 62 | 0.02 | 0.876 | 0.977 |
| Gyrification | CA4 | Age (y) | 64 | 0.09 | 0.47 | 0.965 |
| Gyrification | CA4 | Age at onset (y) | 39 | 0.13 | 0.423 | 0.965 |
| Gyrification | CA4 | Disease duration (y) | 45 | 0.02 | 0.882 | 0.977 |
| Gyrification | CA4 | FIAS per month | 62 | -0.09 | 0.487 | 0.965 |
| Gyrification | Sub | Age (y) | 64 | 0.12 | 0.342 | 0.965 |
| Gyrification | Sub | Age at onset (y) | 39 | 0.22 | 0.182 | 0.965 |
| Gyrification | Sub | Disease duration (y) | 45 | -0.05 | 0.724 | 0.965 |
| Gyrification | Sub | FIAS per month | 62 | 0.06 | 0.625 | 0.965 |
| Thickness | CA1 | Age (y) | 64 | 0.07 | 0.581 | 0.965 |
| Thickness | CA1 | Age at onset (y) | 39 | 0.16 | 0.324 | 0.965 |
| Thickness | CA1 | Disease duration (y) | 45 | 0.03 | 0.868 | 0.977 |
| Thickness | CA1 | FIAS per month | 62 | 0.06 | 0.646 | 0.965 |
| Thickness | CA2 | Age (y) | 64 | -0.05 | 0.708 | 0.965 |
| Thickness | CA2 | Age at onset (y) | 39 | -0.17 | 0.299 | 0.965 |
| Thickness | CA2 | Disease duration (y) | 45 | -0.02 | 0.896 | 0.977 |
| Thickness | CA2 | FIAS per month | 62 | 0.01 | 0.964 | 0.979 |
| Thickness | CA3 | Age (y) | 64 | 0.05 | 0.695 | 0.965 |
| Thickness | CA3 | Age at onset (y) | 39 | 0.07 | 0.681 | 0.965 |
| Thickness | CA3 | Disease duration (y) | 45 | -0.03 | 0.845 | 0.977 |
| Thickness | CA3 | FIAS per month | 62 | -0.1 | 0.427 | 0.965 |
| Thickness | CA4 | Age (y) | 64 | 0.13 | 0.29 | 0.965 |
| Thickness | CA4 | Age at onset (y) | 39 | 0.1 | 0.536 | 0.965 |
| Thickness | CA4 | Disease duration (y) | 45 | 0.07 | 0.65 | 0.965 |
| Thickness | CA4 | FIAS per month | 62 | 0.06 | 0.622 | 0.965 |
| Thickness | Sub | Age (y) | 64 | 0.13 | 0.324 | 0.965 |
| Thickness | Sub | Age at onset (y) | 39 | 0.02 | 0.904 | 0.977 |
| Thickness | Sub | Disease duration (y) | 45 | 0.06 | 0.693 | 0.965 |
| Thickness | Sub | FIAS per month | 62 | 0.17 | 0.194 | 0.965 |
